# Substantia nigra dopamine reshapes inhibition in the amygdala to allow fear extinction plasticity and learning

**DOI:** 10.64898/2026.12.14.773828

**Authors:** S.D Patel, N Rafiei, R Wang, M Kalra, S.R Gilchrist, G.C Gregoriou, S.A Kissiwaa, J Falon, B.L Winters, G.P McNally, E.E Bagley

## Abstract

Fear extinction updates threat memories, but how dopamine enables this process remains unclear. Here we identify a substantia nigra–amygdala pathway that supports extinction learning in rats. Combining synaptic physiology, pharmacology, optogenetics and dopamine imaging, we show that endogenous dopamine acts through D1 receptors to reshape the local environment synaptic environment. Dopamine reduces the amplitude and duration of local GABAergic inhibition in the anteroventral intercalated cell cluster (ITC_av_), without directly hyperpolarizing neurons, potentially creating a permissive environment for synaptic strengthening. Inhibiting nigral terminals during shock omission prevented extinction-associated potentiation of basolateral amygdala–ITC_av_ synapses and impaired extinction learning and subsequent recall. MDMA increased the magnitude and duration of nigral dopamine signals in the ITC_av_, suggesting a potential substrate for its extinction-enhancing effects. These findings establish nigral input as a regulator of extinction-related amygdala plasticity and support a model in which dopamine-mediated disinhibition enables the updating of threat memories.

## Introduction

Fear extinction enables learning that previously threatening stimuli are now safe, but this process is often impaired in anxiety disorders^1^. Understanding the neural mechanisms of fear extinction could reveal how the brain updates threat memories and identify new therapeutic strategies for anxiety disorders, such as MDMA assisted psychotherapy for post-traumatic stress disorder (PTSD). Within the distributed network of brain regions supporting extinction^2–4^ the anteroventral intercalated cell cluster of the amygdala (ITC_av_; also termed the main island, Im) is a particularly compelling but understudied candidate. The ITC_av_ is a large cluster of densely packed GABAergic neurons that lies ventral to the basolateral amygdala (BLA) and wraps around its rostral pole^3,5^. The ITC_av_ exerts inhibitory control over multiple amygdala nuclei^6,7^ and may also influence broader behavioural states through its major projection to the ventral forebrain^8^. The ITC_av_ neurons are recruited by shock omission^3^ and during fear extinction learning and recall^9^ but, unlike the ventromedial ITC cluster (ITC_vm_), where potentiation of glutamatergic inputs and disruption studies support a role in extinction memory formation^3,10–13^ the causal contribution of the ITC_av_ and the mechanisms regulating its involvement remain untested.

Dopamine is a compelling candidate to engage ITC plasticity mechanisms during extinction as the ITC express extremely high levels of dopamine D1 receptors and the densest dopaminergic innervation of the amygdala^14–17^ with particularly prominent overlap of D1 and dopamine innervation in the anterior ITC_av_^14,15^. Although previous studies demonstrate that exogenously applied dopamine can suppress local GABAergic transmission through D1-dependent mechanisms^6^ and reduce ITC_av_ neuronal excitability in juvenile mice^18^, whether endogenous dopamine reshapes ITC_av_ synaptic function to support extinction plasticity and learning remains unresolved.

The ventral tegmental area (VTA) dopamine neurons and D1 receptor signalling have been implicated in extinction learning and recall^17,19,20^. However, the dopaminergic input to the ITC_av_ may arise predominantly from the substantia nigra (SN) rather than the VTA^21–25^ which raises the question of whether a distinct nigral pathway regulates ITC_av_ plasticity during extinction. Here, we show that endogenous dopamine reshapes the synaptic environment within the ITC_av_ and that a newly characterised nigral dopaminergic input to this cluster is essential for effective extinction-related plasticity and learning. Finally, we found that MDMA, which enhances fear extinction across species^26^, increases both the magnitude and duration of the nigral dopamine signal in the ITC_av_ providing a potential neural substrate that could contribute to MDMA assisted psychotherapy.

## Results

### Midbrain endogenous dopamine inhibited local ITC_av_ synapses without impacting intrinsic excitability

The ITC_av_ receives some of the densest dopaminergic innervation in the amygdala^14^, with putative inputs arising from either the SN or VTA^21–25^. To identify the principal source of the dopaminergic inputs we injected AAV8-hSyn-hChR2(H134R)-EGFP or AAV5-hSyn-ChrimsonR-tdT (acting as fluorescent tracers) into the SN or VTA^21,22^ respectively and examined terminal density in the ITC_av_. SN injections produced the highest fibre density in the ITC_av_ (Supp Fig. 1), which is consistent with VTA injections not labelling the anterior ITC^17^, and we therefore focused subsequent experiments on the nigro-ITC pathway. To determine whether the SN terminals release dopamine in the ITC_av_, we combined pre-synaptic optogenetic stimulation with post-synaptic dopamine imaging in acute amygdala slices. We injected AAV5-hSyn-ChrimsonR-tdT into the SN to enable optical stimulation of SN axon terminals in the ITC_av_, and AAV9-hSyn-GRAB_DA2h_ into the base of the BLA to express the dopamine biosensor GRAB_DA2H_ in the BLA and ITC_av_ (Fig. 1A; Supp Fig. 2A). This strategy yielded robust TdT^+^ cell bodies in the SN (Fig. 1B) together with dense terminal labelling in the ITC_av_ (Fig. 1C, left). We found GRAB_DA2H_ positive cells in both the BLA and ITC_av_ (Fig. 1C, right) but isolated dopamine signals in the ITC_av_ by using a high power (40x) objective and imaging away from the BLA/ITC_av_ border. Optogenetic activation of nigral inputs evoked a clear increase in GRAB_DA2H_ ΔF/F_0_ in the ITC_av_ (Fig. 1D – G) indicating dopamine release from SN terminals. This signal was abolished by the D2 receptor antagonist eticlopride (Fig. 1E – G) confirming sensor specificity. In contrast, blockade of dopamine reuptake with the DAT inhibitor cocaine left the peak response unchanged but prolonged the GRAB_DA2H_ signal, thereby increasing the area under the curve (AUC; Fig. 1D – G). Together, these findings demonstrate that SN projections release dopamine in the ITC_av_ and that cocaine does not enhance release but reduces dopamine reuptake.

**Figure 1.**
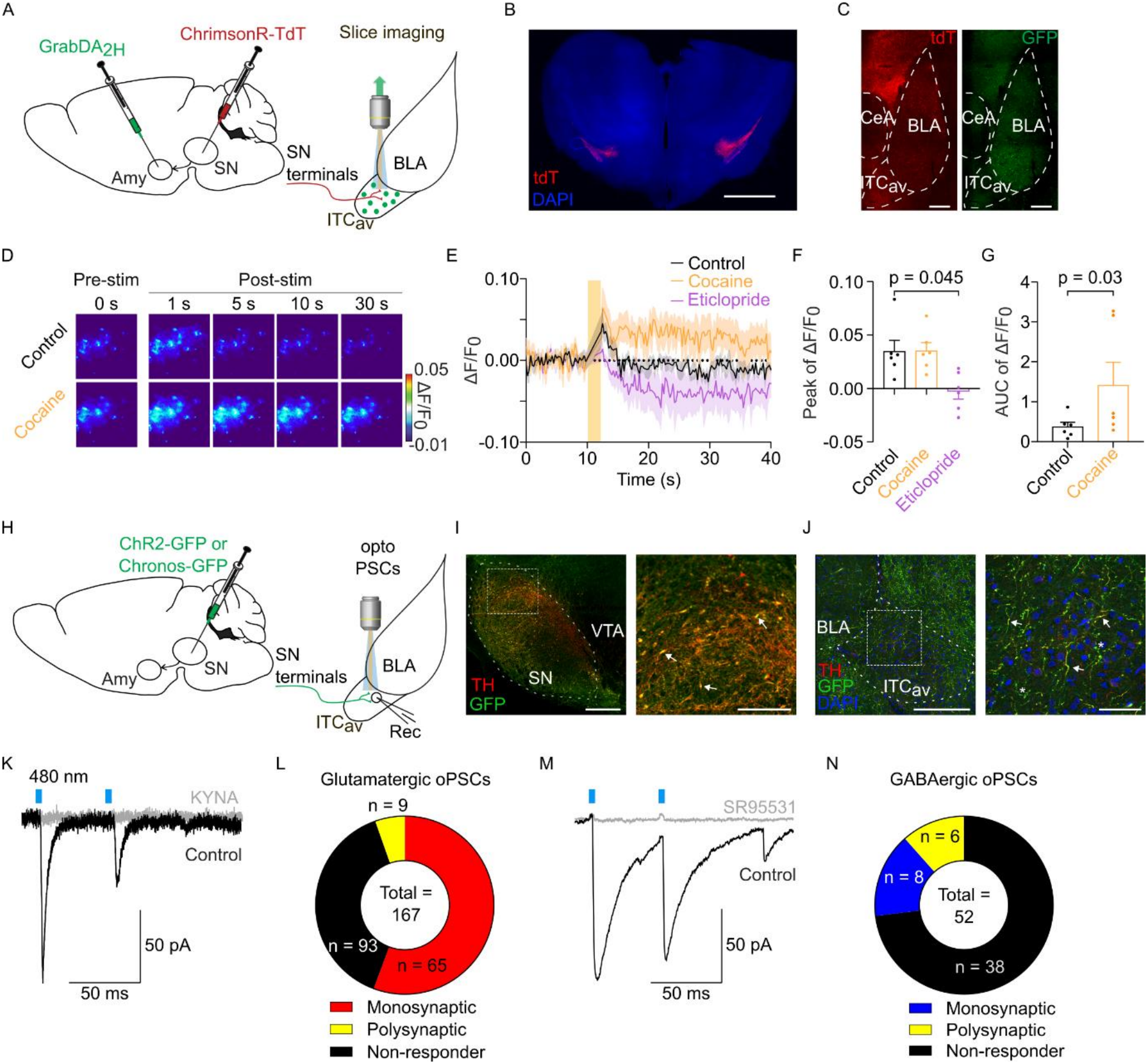
Nigral inputs to the ITC_av_ predominantly released dopamine and glutamate. **A.** Left, schematic of SN AAV5-hSyn-ChrimsonR-tdT and amygdala AAV9-hSyn-GRAB_DA2h_ injections. Right, amygdala cartoon indicating the imaging location. ITC_av_ GRAB_DA2H_ responses were recorded pre and post optical stimulation of SN terminals. **B.** Representative confocal images of Chrimson-tdT (tdT, red) fluorescence at the SN injection site (scale bar 2 mm, Bregma -5.6 mm). **C.** Representative confocal images of Left: Chrimson-tdT (tdT) fluorescence (RED) of SN terminals in the amygdala, including the ITC_av_. Right: GRAB_DA2H_ flourescence (GREEN) in the amygdala with positive cell bodies at the base of the BLA and the ITC_av_ (scale bars 250 µm). **D.** Representative images of GRAB_DA2H_ ΔF/F_0_ in the ITC_av_ before SN Chrimson optical stimulation (“Pre-stim”) and after SN Chrimson stimulation (post-stim) under control conditions (top row) or during cocaine superfusion (10 µM, bottom row). **E.** Grouped traces of GRAB_DA2H_ ΔF/F_0_ over time in response to SN Chrimson optical stimulation in control, cocaine (10 µM) or eticlopride (10 µM). Shaded bar indicates time of optical stimulation of SN terminals. Traces represent mean ± SEM, n = 6 slices from n = 3 rats. **F, G.** Bar chart summary of the Peak (F) and AUC (G) GRAB_DA2H_ΔF/F_0_ in control, cocaine (10 µM) or eticlopride (10 µM). (F) No difference in peak GRAB_DA2H_ ΔF/F_0_ was seen after cocaine but the signal was abolished in the presence of eticlopride (repeated-measures one-way ANOVA F (1.52, 7.58) = 8.17, p = 0.02, Holm-Šídák’s multiple comparisons test, Control vs Cocaine p = 0.94). (G) Cocaine superfusion increased the total AUC of GRAB_DA2H_ ΔF/F_0_ compared to control conditions (Wilcoxon matched-pairs signed rank test, W = 21). Each data point represents an individual experiment repeat, columns represent mean ± SEM.**H.** Left, schematic of nigral AAV8-hSyn-ChR2(H134R)-EGFP or AAV5-hSyn-Chronos-GFP injection. Right, amygdala cartoon depicting the slice electrophysiology configuration. The response to optical stimulation of SN terminals was recorded from ITC_av_ neurons (Rec). **I.** Representative confocal images of GFP and tyrosine hydroxylase immunoreactivity (TH) in the SN injection site (scale bar 500 µm) with the area in the white box shown at higher magnification at right (scale bar 200 µm). Arrows indicate SN cells that co-expressed GFP and TH immunoreactivity. **J.** Representative confocal images of GFP (GREEN), tyrosine hydroxylase immunoreactivity (TH, RED) and DAPI in the amygdala (scale bar 200 µm) with the area in the white box within the ITC_av_ shown at higher magnification at right (scale bar 50 µm). Arrows indicate terminals that co-expressed GFP and TH immunoreactivity, * indicate GFP^+^ only fibres. **K.** Representative fast oPSCs recorded from ITC_av_ neurons in response to pairs of 480 nM light pulses (blue rectangle) 50ms apart under control condition or during superfusion of kynurenic acid (KYNA; 10 mM). **L.** Pie chart showing number of ITC_av_ neurons that received glutamatergic oPSCs and whether these synaptic inputs were defined as mono- or poly-synaptic inputs according to jitter analysis of their latency to onset. **M.** Representative slower oPSCs recorded from ITC_av_ neurons in response to pairs of 480 nM light pulses (blue rectangle) 50ms apart under control condition or during superfusion of SR95531 (10 µM). **N.** Pie chart showing number of ITC_av_ neurons that received GABAergic oPSCs and whether these synaptic inputs were defined as mono- or poly-synaptic inputs according to jitter analysis of their latency to onset.

To test whether SN terminals in the ITC_av_ co-release classical neurotransmitters in addition to dopamine we injected AAV8-hSyn-ChR2(H134R)-EGFP or AAV5-hSyn-Chronos-GFP into the SN, enabling optogenetic stimulation of nigral terminals in ITC_av_ containing slices (Fig. 1H; Supp Fig. 2B). We observed GFP^+^ somata in the SN (Fig. 1I) and GFP^+^ terminals in the ITC_av_, a subset of which partially overlapped with tyrosine hydroxylase (TH^+^) fibres (Fig. 1J), consistent with both dopaminergic and potentially non-dopaminergic nigral projections to the ITC_av_. Optical activation of opsin-expressing SN neurons evoked action potentials and inward currents in current- and voltage-clamp respectively (Supp Fig. 3), confirming reliable optical control of SN neurons. To determine whether SN terminals release neurotransmitters other than dopamine we optically activated SN terminals and recorded the resulting response from ITC_av_ neurons. To isolate glutamatergic and GABAergic post-synaptic currents, we used either a K-gluconate internal solution and held cells at –70 mV to detect glutamatergic responses or 0 mV for GABAergic responses. In parallel experiments, a CsCl-based internal solution was used with neurons held at -70 mV, with receptor antagonists applied as required (Fig. 1K - M). We found that optical stimulation of SN terminals generated fast postsynaptic currents in 48% of ITC_av_ cells (81/172). If oPSCs were observed, we classified them as monosynaptic if the latency to onset exhibited synaptic jitter < 0.7 ms (Supp Fig. 4A), based on previously defined parameters^6,27^. Among responsive neurons with monosynaptic nigral inputs, 90% of optically evoked postsynaptic currents were glutamatergic (65/73), whereas only 10% were GABAergic (8/73; Fig. 1K – N) and ∼10% of ITC neurons received both glutamatergic and GABAergic nigral inputs. Monosynaptic responses were further characterised (Supp Fig. 4B-E). Together, these data indicate that SN projections to the ITC_av_ are dominated by dopaminergic neurons and frequently co-release glutamate whilst GABA corelease is seldom. This suggests these inputs may arise from the population of VGLUT-TH positive neurons in the SN^21,22^ which are responsive to aversive stimuli^28^. This data indicates that SN dopaminergic and glutamatergic neurons constitute the dominant midbrain input to the ITC_av_ and that this ITC cluster is differentially innervated from the VTA/GABA midbrain input to the ITC_vm_^7^.

Once released from the SN terminals dopamine could act at multiple sites in the ITC_av_. The ITC_av_ make abundant inhibitory synapses within the ITC_av_^29,30^, including direct connections as defined by paired recordings from ITC_av_-ITC_av_ neurons^29,31^, which strongly control neighbouring ITC_av_ neuron activity^6,18^. To determine how dopamine affects the GABAergic synaptic connections between ITC neurons we recorded from ITC_av_ neurons and stimulated locally within the ITC_av_ (Fig. 2A top). As seen previously^6^, stimulation within the ITC_av_ triggered postsynaptic currents that were completely inhibited by the specific GABA_A_ antagonist SR95531 (Control: 610 ± 147 pA; SR95531: 20.6 ± 0.7 pA; n = 5; Student’s two-tailed paired t-test p = 0.02; Fig. 2A bottom). Given cocaine increased endogenous dopamine signalling in the ITC_av_ (Fig. 1E – F), we bath applied cocaine and found that cocaine inhibited the eIPSC amplitude by ∼30% (Fig. 2B, D). This effect was prevented by pre-application of the D1 receptor family antagonist SCH23390 (Fig. 2C, D). These findings indicate that preventing dopamine reuptake sufficiently elevates extracellular dopamine concentrations in the ITC_av_ to activate D1 receptors and inhibit local GABAergic inhibition. Superfusion of dopamine also inhibited locally stimulated eIPSC amplitude (Fig. 2E) but to a greater extent (∼50%; Fig. 2E, G), consistent with our previous findings in the ITC_av_^6^ and as seen in other ITC clusters^7^. As with the endogenous dopamine effect, this effect of exogenous dopamine effect was blocked by SCH23390 (Fig. 2F, G) demonstrating the D1 mediated inhibition. We next constructed a concentration-response curve for dopamine inhibition of eIPSC amplitude and found an EC_50_ of 2.0 µM. Plotting the cocaine-induced inhibition onto this concentration-response curve it indicates that cocaine elevated the endogenous extracellular dopamine concentration to ∼2.5 µM (Fig. 2H). Consistent with our previous work^6^ D1 receptor activation by dopamine (Fig. 2I) accelerated the eIPSC decay kinetics (Fig. 2l), without altering the PPR (Fig. 2J). Cocaine also accelerated the eIPSC decay kinetics (Supp Fig. 5B). Previous studies have shown that exogenous dopamine acting at D1 receptors suppress GABAergic inhibition within and between other ITC clusters^6,7^. These current findings significantly extend our understanding of dopamine actions as they indicate that in the ITC_av_ endogenously released dopamine significantly reshapes GABAergic inhibition by significantly reducing the amplitude and shortening the timespan of the local inhibition.

**Figure 2.**
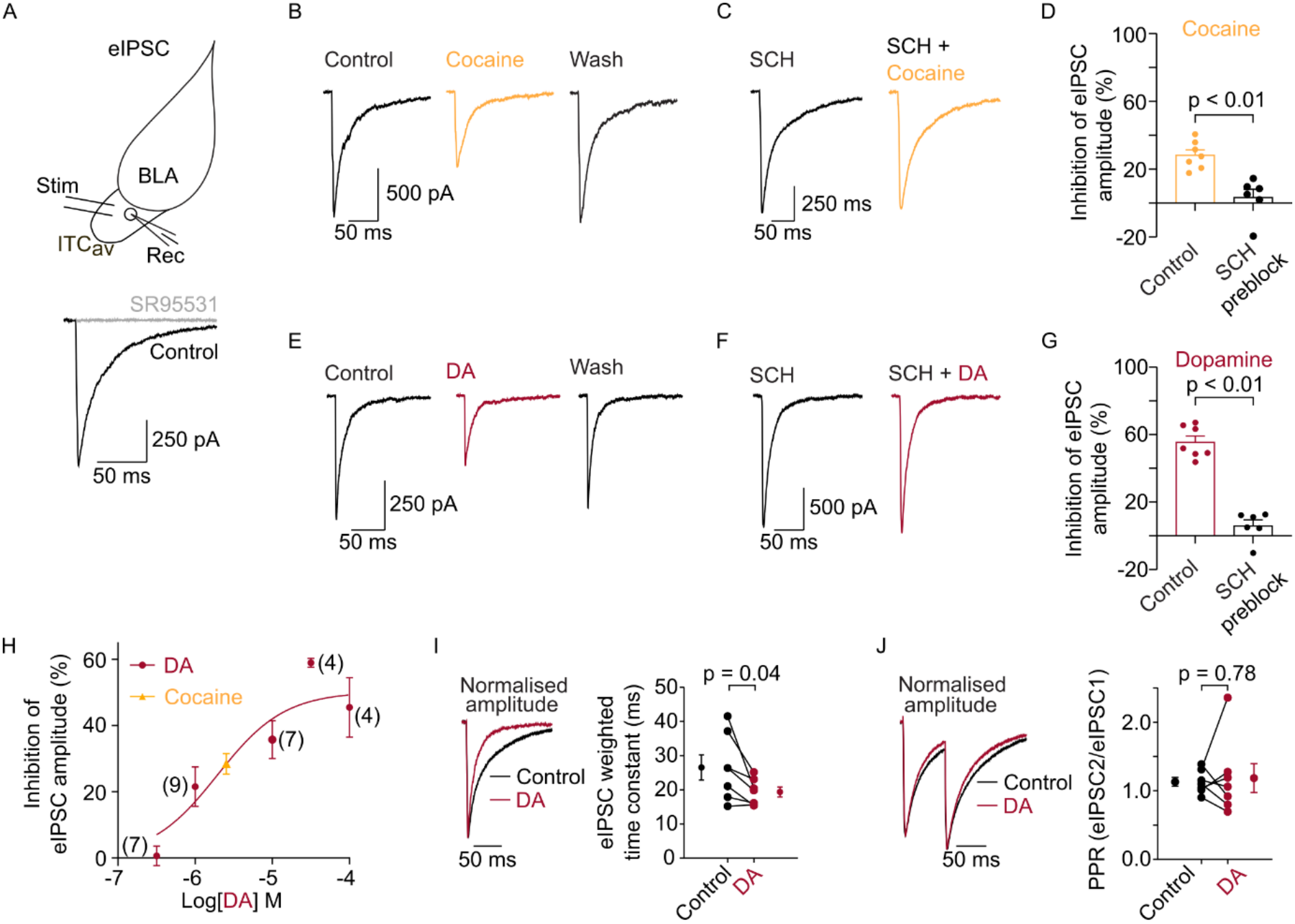
Endogenous dopamine inhibited local ITC_av_ GABAergic synapses via the D1 receptor. **A.** Top, schematic of the amygdala slice electrophysiology setup. Bipolar stimulating electrodes were placed in the ITC_av_, and the response of ITC_av_ neurons to this stimulation (Stim) was recorded (Rec). Bottom, representative traces showing stimulation of the ITC_av_ resulted in evoked inhibitory post-synaptic currents (eIPSC) that were blocked by SR95531 (10 µM) demonstrating the GABAergic nature of the PSC. **B.** Representative traces of IPSCs evoked by local ITC_av_ stimulation during control conditions and eIPSC amplitude inhibition by cocaine (10 µM). **C.** Representative traces of eIPSCs during pre-block with the D1 antagonist SCH23390 (10 µM, SCH) which prevents subsequent inhibition of eIPSC amplitude by cocaine (10 µM). **D.** Summary bar chart of cocaine (10 µM) inhibition of local ITC_av_ eIPSC amplitude in control condition and that this inhibition was significantly reduced by pre-block with SCH23390 (10 µM). Welch’s two-tailed unpaired t-test, each data point represents an individual experiment repeat, columns represent mean ± SEM. **E, F.** Representative traces of eIPSCs showing inhibition of local ITC_av_ eIPSC amplitude by dopamine (30 µM) in control (E) but not in SCH23390 (10 µM, F). **G.** Summary bar chart of dopamine (30 µM) inhibition of local ITC_av_ eIPSC amplitude in control but not in SCH23390 (10 µM). Welch’s two-tailed unpaired t-test, each data point represents an individual experiment repeat, columns represent mean ± SEM. **H.** Concentration-response curve of dopamine inhibition of local ITC_av_ eIPSC amplitude. The average cocaine (10 µM) inhibition of local ITC_av_ eIPSC amplitude (n = 7) was plotted on the curve. Each data point represents mean ± SEM and n values are presented in brackets. R^2^ 0.60, Hill slope 1.00, bottom constrained to 0 % inhibition. **I.** Left, eIPSCs normalised to their peak amplitude under control conditions and in dopamine (30 µM). Right, summary plot of eIPSC weighted time constant before and during dopamine (30 µM) showing dopamine significantly quickened the weighted time constant of local ITC_av_ eIPSCs. Student’s two-tailed paired t-test, data points connected by a line represent data from an individual neuron, grouped data shown as mean ± SEM. **J.** Left, eIPSCs in response to paired electrical stimuli normalised to the peak of the first eIPSC under control conditions and in dopamine (30 µM). 1^st^ peak amplitude normalised traces overlayed demonstrating dopamine (30 µM) did not alter the paired-pulse ratio of local ITC_av_ eIPSCs. Right, summary plot of eIPSC paired pulse ratio (PPR) under control conditions and in dopamine (30 µM). Dopamine did not alter the paired-pulse ratio of local ITC_av_ eIPSCs. Student’s two-tailed paired t-test, data points connected by a line represent data from an individual neuron, grouped data shown as mean ± SEM.

Once released from nigral terminals dopamine could also directly inhibit ITC_av_ neuron excitability. In juvenile mice, D1 receptors can activate GIRK channels and reduce neuronal excitability in neurons from other ITC clusters^5,7^ although this coupling appears to diminish with maturation^32^. Whilst dopamine does directly reduce the excitability of ITC_av_ neurons from juvenile mice^18^ whether this persists into adulthood is unknown. To determine whether a similar postsynaptic mechanism operates in adult rat ITC_av_ neurons, we performed whole-cell recordings using a K-gluconate internal solution and held neurons at −50 mV (Fig. 3A). Dopamine failed to evoke an outward current in ITC_av_ neurons (Fig. 3B, C), and to verify that adult ITC_av_ neurons retain the capacity to recruit Gαi/o-GIRK signalling, we tested µ-opioid receptor (MOR) activation, which activates GIRK channels in ITC_av_ cells^29,33^. The MOR agonist met-enkephalin induced outward currents (Fig. 3B, C), and current–voltage analysis showed a reversal potential consistent with a K^+^ conductance (Fig. 3D – F), consistent with GIRK activation. Likewise, dopamine did not alter the resting membrane potential, whereas met-enkephalin significantly hyperpolarised the ITC_av_ neurons (Fig. 3G, H). These results indicate that, in adult rat ITC_av_ neurons, dopamine does not inhibit neuronal excitability, unlike juvenile mouse ITC_av_^18^. Instead, dopamine’s dominant action in the ITC_av_ is to promote disinhibition through the combination of relieving local GABA control with no impact on intrinsic excitability.

**Figure 3.**
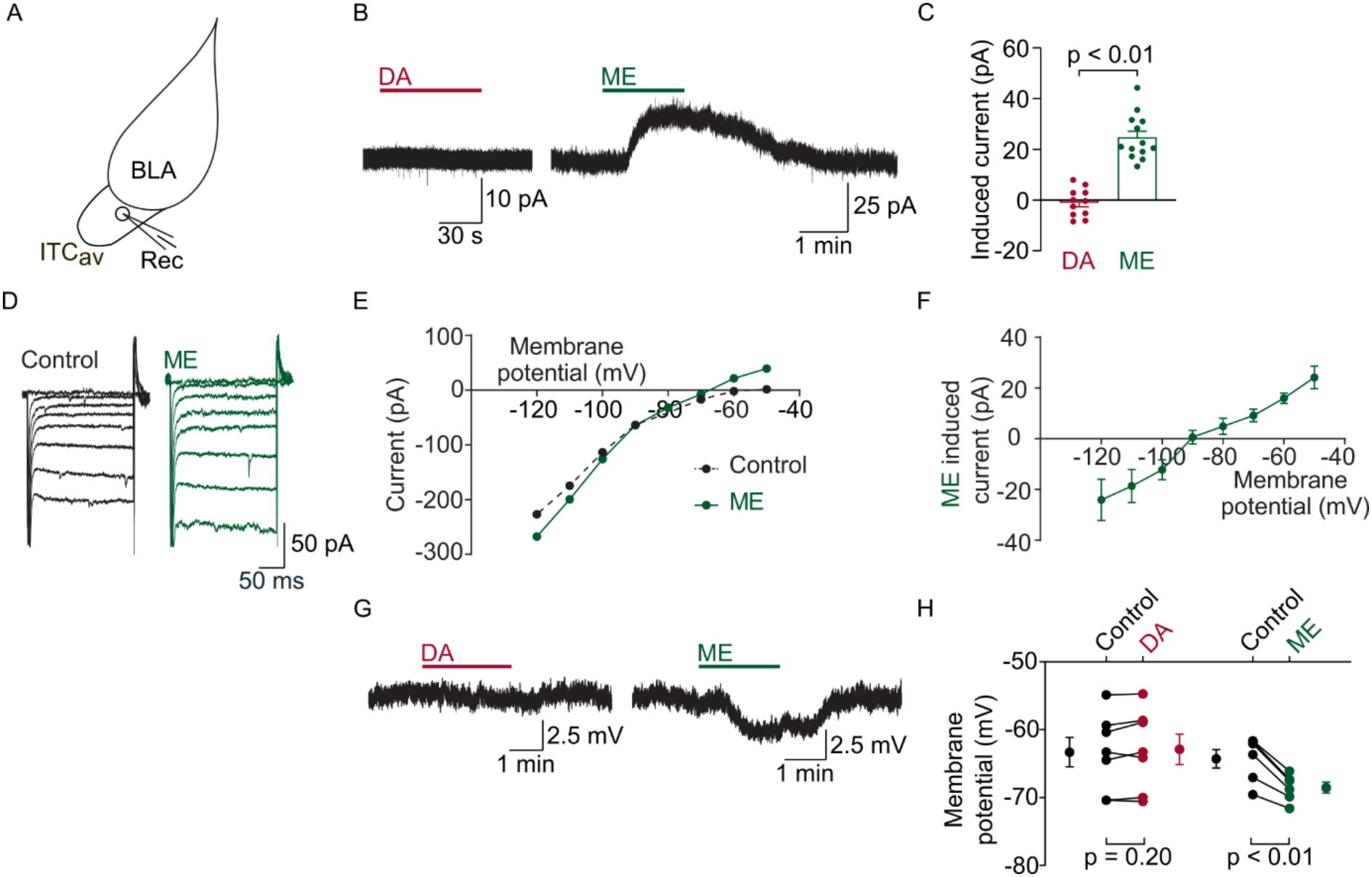
Dopamine does not directly reduce excitability or induce inhibitory currents in ITC_av_ neurons. **A.** Schematic of the slice electrophysiology setup to record (Rec) ITC_av_ neuronal currents and excitability. **B.** Left, Example current recordings showing that dopamine (DA, 30 µM) did not but the opioid agonist met-enkephalin (ME, 10 µM) evoked an outward current in an ITC_av_ neuron voltage clamped to -56mV. **C.** Summary bar chart of dopamine (30 µM) or ME (10 µM) induced currents. Student’s two-tailed unpaired t-test, each data point represents an individual experiment repeat, columns represent mean ± SEM. **D.** Currents produced by voltage steps from −56 mV to −136 mV in −10 mV increments before (left) and during ME (10 µM) application (right). **E.** Plot of the peak current at each voltage before and during ME (10 µM) application for the cell shown in D. **F.** Subtracted current-voltage for the ME current (current in ME-current under control conditions). The reversal potential was determined by the point where the plot crosses the abscissa. The ME current reversed polarity close to E_K_ (∼ -90 mV; n = 7). Each data point represents mean ± SEM. **G.** Left, Example voltage recordings showing that dopamine (30 µM) did not but that ME (10 µM) evoked a negative voltage shift in an ITC_av_ neuron. **H.** Summary plots of the membrane potential of ITC_av_ neurons before and during dopamine (30 µM) or ME (10 µM) indicating that only ME evoked a significant change in membrane potential. Student’s two-tailed paired t-test, data points connected by a line represent an individual experiment repeat, grouped data shown as mean ± SEM.

### ITC_av_ neurons directly inhibited vlPAG projecting, CeM neurons

Dopamine relieving postsynaptic ITC_av_ neurons of GABA control without direct inhibition of intrinsic excitability likely creates an ideal environment for coincidence activation by glutamatergic inputs such as the BLA, mPFC or SN. In turn, this could lead to short-term inhibition of downstream ITC_av_ targets (e.g. CeM) and/or longer lasting synaptic plasticity that ultimately impacts on downstream targets. Changes in ITC_av_ activity could impact on fear related behaviours, such as freezing, through inhibition of CeM neurons that project to the ventrolateral periaqueductal grey (vlPAG). This is possible as ITC_av_ neurons send projections to and release GABA onto CeA neurons^6^, but whether these are PAG projecting neurons is not known. We therefore injected retrograde fluorospheres into the vlPAG and subsequently recorded from fluorosphere positive CeM neurons (Fig. 4A). Post-hoc imaging confirmed the vlPAG fluorosphere injection sites (Fig. 4B left) and successful recording of CeM neurons that project to the vlPAG, demonstrated by biocytin filled CeM neurons that contained fluorospheres (Fig. 4B right). Stimulation of ITC_av_ resulted in inward currents that were completely abolished by GABA_A_ antagonist, SR95531 (Fig. 4C, D) demonstrating ITC_av_ neurons directly synapse with, and release GABA onto vlPAG projecting, CeM neurons. This indicates that changes in ITC_av_ or synaptic plasticity during fear extinction learning could directly impact on CeM-PAG projecting neurons and thus strongly impact on fear related behaviours mediated by the PAG.

**Figure 4.**
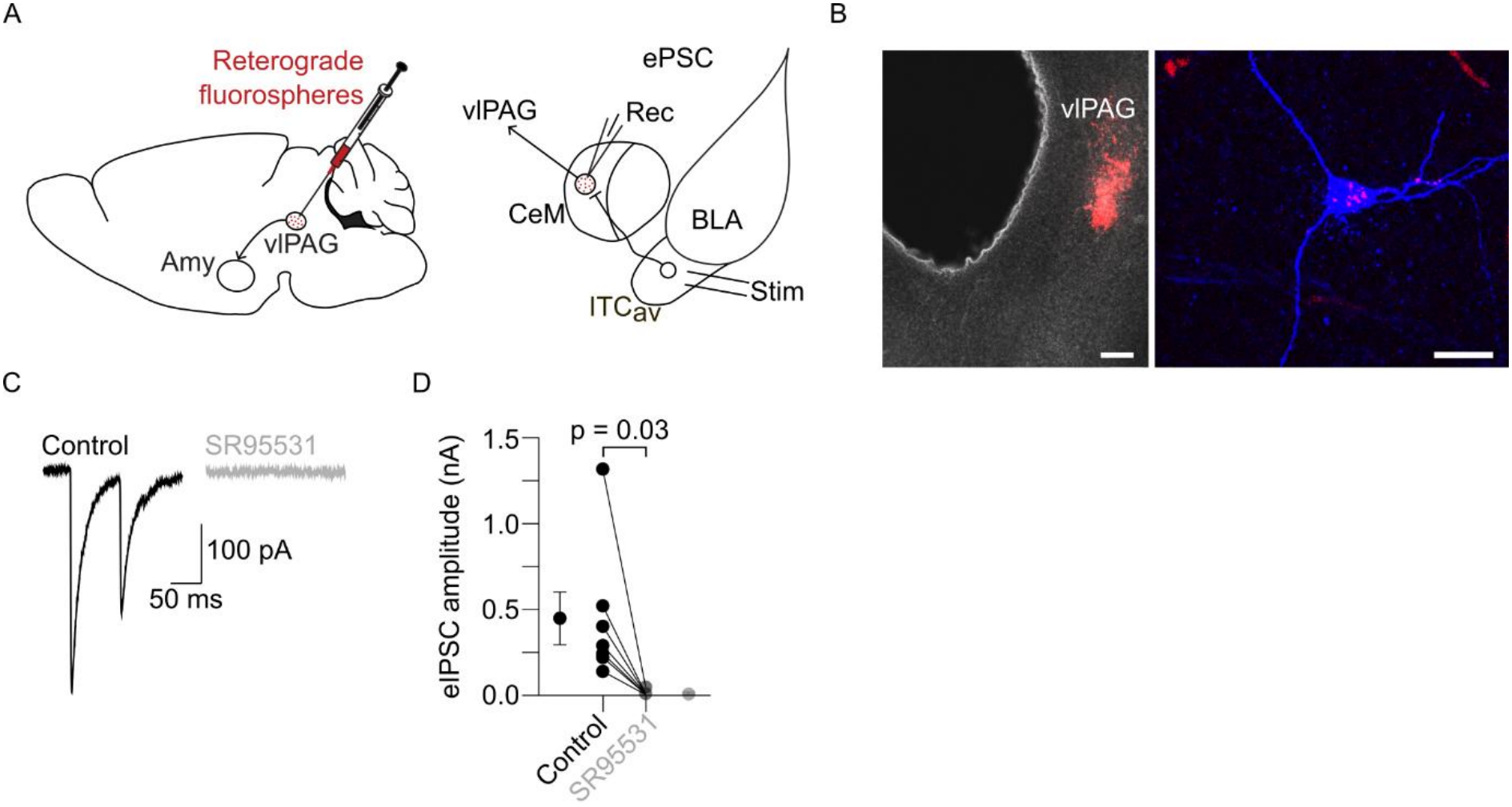
ITC_av_ directly inhibited PAG projecting CeM neurons. **A.** Left, schematic of vlPAG rhodamine retrograde bead injection Right, diagram of the amygdala demonstrating the slice electrophysiology setup in which CeM neurons positive for rhodamine beads are recorded (Rec) whilst the ITC_av_ was stimulated (Stim). **B.** Left, image of PAG showing representative injection location of rhodamine beads (scale bar 250 µm). Right, retrogradely labelled CeM neuron (red) that was biocytin filled (blue; scale bar 25 µm) demonstrating successful recording of PAG projecting, CeM neurons. **C.** Representative traces of eIPSCs recorded from a bead positive CeM neuron following paired stimulation of the ITC_av_ and their inhibition by SR95531 (10 µM) demonstrating the GABAergic nature of the current. **D.** Right, Summary plot of the eIPSC peak amplitude before and during SR95531 (10 µM) Student’s two-tailed paired t-test, data points connected by a line are data from a single neuron and represent an individual experiment repeat, mean ± SEM (N=7 neurons recorded from 5 rats).

### SN inputs to the ITC_av_ are required for extinction learning and the underlying plasticity

We have shown that dopamine strongly inhibits and reshapes GABAergic control of ITC_av_ neurons, without producing detectable postsynaptic inhibition (Figs. 2 – 4). Thus SN-derived dopamine is likely to strongly disinhibit ITC_av_ neurons and in the presence of convergent glutamatergic input from the BLA, mPFC, or SN (Fig. 1) enable enhanced inhibition of PAG projecting, CeM neurons (Fig 4). This mechanism could facilitate ITC_av_ recruitment and plasticity that support extinction behaviours. We therefore asked does this nigral dopaminergic input adjust behaviour in the moment or does it adjust behaviour in the future by regulating learning^34^, as it has been previously suggested that a combination of glutamate and dopamine might do in the ITC_av_^14^. We therefore tested the contribution of the nigral projection to the ITC_av_ during fear extinction by virally expressing the inhibitory GPCR-based opsin eOPN3 in the SN to suppress transmitter release selectively at ITC_av_ terminals. This mosquito-based opsin was chosen as it inhibits neuronal terminal fields more robustly and consistently than other optogenetic approaches^35^. We first validated the ability of eOPN3 to inhibit dopamine release in the ITC_av_ in our combined optogenetic and imaging experiment (Fig. 1A, 5A - C). When Chrimson was expressed alone in the SN, optical activation of SN terminals in slices increased the GRAB_DA2H_ ΔF/F_0_ in the ITC_av_ (Fig. 5C) as previously demonstrated (Fig. 1D – G). When eOPN3 was co-injected and overexpressed in the same SN terminals, the increase in ΔF/F_0_ was abolished (Control: 6.17 ± 1.46 ΔF/F_0_, eOPN3: 0.34 ± 0.81 ΔF/F_0_; Student’s two-tailed unpaired t-test, p < 0.01; n = 5 and 6 respectively; Fig. 5B, C), demonstrating eOPN3 activation effectively suppressed SN dopamine release in the ITC_av_.

**Figure 5.**
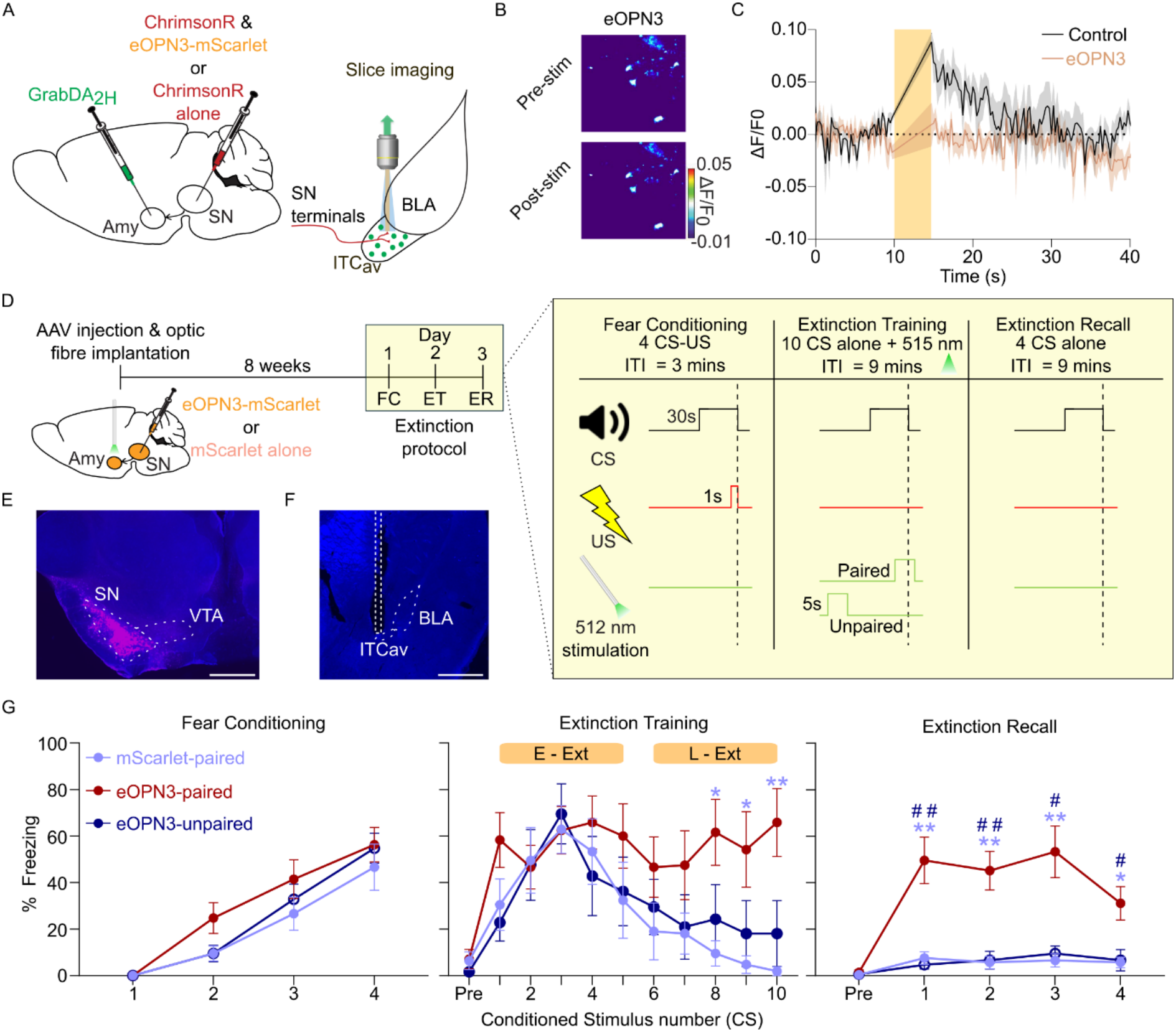
Nigral inputs to the ITC_av_ are required for fear extinction learning and expression. **A.** Left, schematic of SN injection of AAV5-hSyn-ChrimsonR-tdT alone or with AAV1-hsyn1-SIO-eOPN3-mscarlet-wpre and AAV1.hSyn.Cre.WPRE.hGH and amygdala AAV9-hSyn-GRAB_DA2h_ injection. Right, amygdala diagram depicting the amygdala slice imaging setup. ITC_av_ GRAB_DA2H_ responses were recorded pre and post optical stimulation of SN projections. **B.** Representative images of GRAB_DA2H_ ΔF/F_0_ in eOPN3 (n = 5) pre and post optical stimulation of SN terminals. **C.** Group summary traces of the GRAB_DA2H_ ΔF/F_0_ in response to optical stimulation in control or eOPN3. Shaded bar indicates time of optical stimulation of SN terminals and eOPN3. **D.** Left, experimental timeline showing SN injections of AAV1.hSyn.Cre.WPRE.hGH and AAV1-hsyn1-SIO-eOPN3-mscarlet-wpre or AAV1-hSyn-mScarlet before an 8 week expression period and subsequent 3 day extinction protocol consisting of fear conditioning (FC), extinction training (ET) and extinction recall (ER). Right, detailed extinction protocol showing timing of tone (conditioned stimulus; CS), footshocks (unconditioned stimulus; US) and optical 512 nM stimulation. **E, F.** Example images of SN injection site (E; scale bar 750 µM) and amygdala optic fibre placement over the ITC_av_ (F; scale bar 1 mm) demonstrating mScarlet positive SN cell bodies and the optic fibre placement over the ITC_av_. **G.** Grouped freezing levels of animals in mScarlett-paired (n = 7), eOPN3-paired (n = 8) and eOPN3-unpaired (n = 7) groups across the extinction protocol. Left: Fear conditioning, all groups acquired auditory fear conditioning equivalently. % freezing increased across all CS presentations (two-way RM ANOVA, main effect of CS presentation: F(2.21, 44.12) = 61.29, p < 0.01), with no main effect of behavioural group (F(2, 20) = 1.46, P = 0.26) and no group × CS interaction (F(4.41, 44.12) = 0.81, P = 0.54). No group differed from any other at any CS presentation (Tukey’s multiple comparisons test, all p > 0.13). Middle: During extinction training, there was no overall difference in % freezing levels between behavioural groups (two-way RM ANOVA, F(2, 19) = 3.45, P = 0.052) nor was there an observed difference in freezing during early extinction (E – Ext, CS 1 – 5, two-way RM ANOVA, F (2, 19) = 1.54, P = 0.24), however there was a significant difference in freezing levels during late extinction (L – Ext, CS 6 – 10, two-way RM ANOVA, F(2, 19) = 4.98, P = 0.018; Tukey’s multiple comparisons test). Right: During extinction recall eOPN3-paired animals showed elevated freezing during recall (main effect of behavioural group: F(2, 20) = 17.83, p < 0.01), freezing more than mScarlet-paired (CS1 – CS4, p = 0.003 – 0.019) and eOPN3-unpaired animals (CS1–CS4, p = 0.004 – 0.033, Tukey) during every CS presentation. (*, # p < 0.05; **, # # p < 0.01; * eOPN3-paired vs mScarlet-paired; # eOPN3-paired vs eOPN3-unpaired). Each data point represents mean ± SEM.

To examine the behavioural relevance of this pathway *in vivo*, we injected either eOPN3-mScarlett or mScarlett alone into the SN and implanted bilateral optic fibres above the ITC_av. b_efore a 3-day fear extinction protocol (Fig. 5D – F; Supp Fig. 6). Following auditory fear conditioning, during extinction training (day 2), each behavioural group received either a paired (eOPN3-paired; mScarlett-paired) or unpaired (eOPN3-unpaired) 5 second light pulse with shock (US) omission. All groups acquired auditory fear conditioning equivalently, with no differences in freezing during training among eOPN3-paired, eOPN3-unpaired and mScarlett-paired animals (Fig. 5G, left), indicating comparable baseline fear learning. Unlike during fear conditioning, the percentage of time spent freezing differed significantly between these groups across the overall extinction session (CS 1–10, excluding the pre-CS period). There was a significant main effect of behavioural group (p = 0.0311) and trial (p = 0.0018), with no significant group × trial interaction (p = 0.4766). Follow-up comparisons detected significant between-group differences only during late extinction (L-Ext, CS 6–10). Analysis across these later trials revealed a significant main effect of behavioural group (two-way RM ANOVA, F(2, 19) = 4.861, p = 0.02, Fig. 5G, middle). These findings suggest that differences in freezing behaviour between groups became more pronounced during the later stages of extinction training, consistent with suppression of SN→ITC_av_ projections reducing extinction acquisition. This deficit persisted during extinction recall on the following day, where eOPN3-paired animals continued to exhibit higher freezing throughout the session (Fig. 5G, right), suggesting that SN input to the ITC may contribute to the formation and retention of extinction memory.

Extinction learning has previously been associated with potentiation of basolateral amygdala (BLA) synapses onto ITC_vm_^10^, with a pronounced postsynaptic component reflected by increased AMPA/NMDA ratios and a more modest presynaptic component indicated by reduced PPR^10^. Given the strong dopaminergic disinhibition of ITC_av_ neurons and the requirement for nigral afferents during extinction demonstrated here, we asked whether extinction likewise strengthens BLA-ITC_av_ synapses and whether silencing nigral inputs prevents this plasticity. To test this, we prepared brain slices from naïve rats and from rats that had undergone fear extinction 24 h earlier, either with or without inhibition of SN inputs to ITC_av_ (Fig. 5) and recorded from ITC_av_ neurons while electrically stimulating the BLA (Fig. 6A). AMPA/NMDA ratios at the BLA–ITC_av_ synapses differed significantly across the four groups (Kruskal–Wallis test, H(3) = 44.23, p < 0.01; Fig. 6B, C). Relative to naïve rats, both mScarlett-paired and eOPN3-unpaired extinction groups, which exhibited successful behavioural extinction, showed significantly elevated AMPA/NMDA ratios (Dunn’s multiple comparisons test: naïve vs mScarlett-paired, p < 0.01; naïve vs eOPN3-unpaired, p < 0.01; Fig. 6B, C). This indicates extinction-induced postsynaptic facilitation at the BLA–ITC_av_ synapse, analogous to that previously reported for BLA inputs onto ITC_dm/vm_ neurons^10^. In contrast, the eOPN3-paired group, which failed to show behavioural extinction, exhibited significantly lower AMPA/NMDA ratios than both mScarlett-paired and eOPN3-unpaired groups (Fig. 6B, C) and did not differ from naïve animals (naïve:4.17 ± 0.51, n = 29; eOPN3: 5.05 ± 1.44, n = 36; Kruskal–Wallis test, H(3) = 44.23; p > 0.99, Dunn’s multiple comparisons test; Fig. 6B, C). These findings indicate that SN-to-ITC_av_ transmission during shock omission is required for extinction-associated postsynaptic potentiation at the BLA–ITC_av_ synapse.

**Figure 6.**
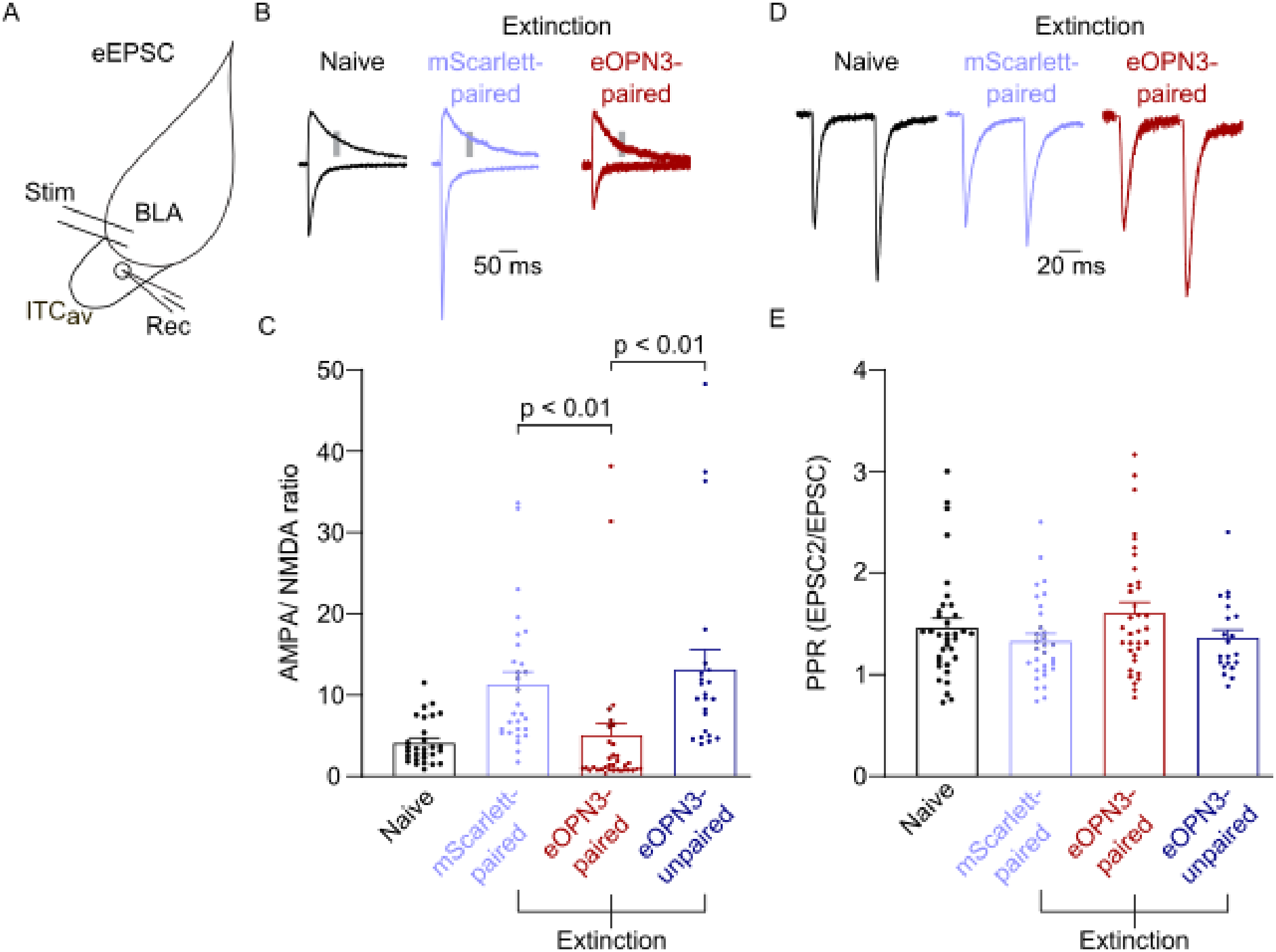
Suppression of nigral inputs to the ITC_av_ prevented potentiation of BLA-ITC_av_ synapses. **A.** Left, schematic of the slice electrophysiology setup to record BLA-ITC_av_ eEPSCs. Bipolar stimulating electrodes were placed at the base of the BLA, and the response of ITC_av_ neurons to this stimulation (Stim) was recorded (Rec). **B.** Representative examples of BLA-ITC_av_ eEPSCs in ITC_av_ neurons voltage clamped to -70mV (inward current) and +40mV (outward current) in neurons from naïve, mScarlett-paired and eOPN3-mScarlett-paired rats. The eEPSC trace amplitude is normalised to the peak outward current in cells from naïve rats. AMPA current amplitudes were measured at –70mV and the grey bars indicate the time window in which the amplitude of the NMDA currents were measured. **C.** Summary bar chart of BLA-ITC_av_ AMPA/NMDA ratios of eIPSCs from naïve (n = 29), mScarlett-paired (n = 29), eOPN3-paired (n = 36) and eOPN3-unpaired (n = 23) groups (Kruskal–Wallis test, H(3) = 44.23, p < 0.01; Dunn’s multiple comparison tests). Each data point represents an individual experiment, columns represent mean ± SEM. **D.** Representative traces of BLA-ITC_av_ eEPSC recorded from ITC_av_ in response to paired electrical stimulation of the BLA. The peak amplitude of the first eIPSC has been normalised to the eIPSC naïve example amplitude for the naïve, mScarlett-paired and eOPN3-mScarlett-paired examples. **E.** Summary bar chart of BLA-ITC_av_ PPR ratios of naïve (n = 35), mScarlett-paired (n = 31), eOPN3-paired (n = 35) and eOPN3-unpaired (n = 21) groups. Kruskal–Wallis test, H(3) = 4.64, p = 0.20. Each data point represents an individual experiment, columns represent mean ± SEM.

In contrast to the robust postsynaptic effect, we detected no significant change in PPR at BLA-ITC_av_ synapses between naïve animals and any extinction-trained group (Kruskal–Wallis test, H(3) = 4.64, p = 0.20 ; Fig. 6D, E). Thus, unlike the BLA→ITC_dm/vm_ pathway, extinction did not produce clear evidence of presynaptic potentiation at BLA→ITC_av_ synapses under our conditions. This discrepancy may reflect cluster-specific differences between ITC_dm/vm_ and ITC_av_ neurons, or methodological differences from prior work, including the later time point examined after extinction and the older age of the animals used here.

Together, these data identify nigral input to ITC_av_ as a critical substrate for successful fear extinction learning and recall and further suggest that this pathway supports extinction by enabling postsynaptic plasticity at BLA→ITC_av_ synapses.

### MDMA potentiated dopamine release into the ITC_av_

Our findings indicate nigral projections to the ITC_av_ gate fear extinction, possibly via dopamine mediated synaptic disinhibition and concomitant glutamatergic excitation. This model predicts that drugs that enhance fear extinction should also enhance dopamine release into the ITC_av_. MDMA provides a probe of this theory as in rodents systemic or intra-BLA MDMA potentiates fear extinction^26,36^ and MDMA is an emerging adjunct to psychotherapy for effective extinction treatment to PTSD patients^37–39^. Additionally, the synaptic and circuit adaptations following MDMA treatment have not been completely explored. We therefore combined optogenetic stimulation of SN terminals, whilst imaging GRAB_DA2H_ in the ITC_av_ (as in Fig. 1 and 5). We found bath application of MDMA significantly increased both the peak and the AUC GRAB_DA2H_ ΔF/F_0_ (Fig. 7A - D). This effect was distinct from that of cocaine, which only prolonged the signal (Fig. 1D – G) without impacting the peak effect, consistent with MDMA both impairing dopamine reuptake and augmenting evoked release from nigral terminals^40^. Enhancement of dopamine signalling in the ITC_av_ is consistent with the model and may, or at least in part, contribute to the neurological adaptations that underly clinical psychotherapy combined with MDMA.

**Figure 7.**
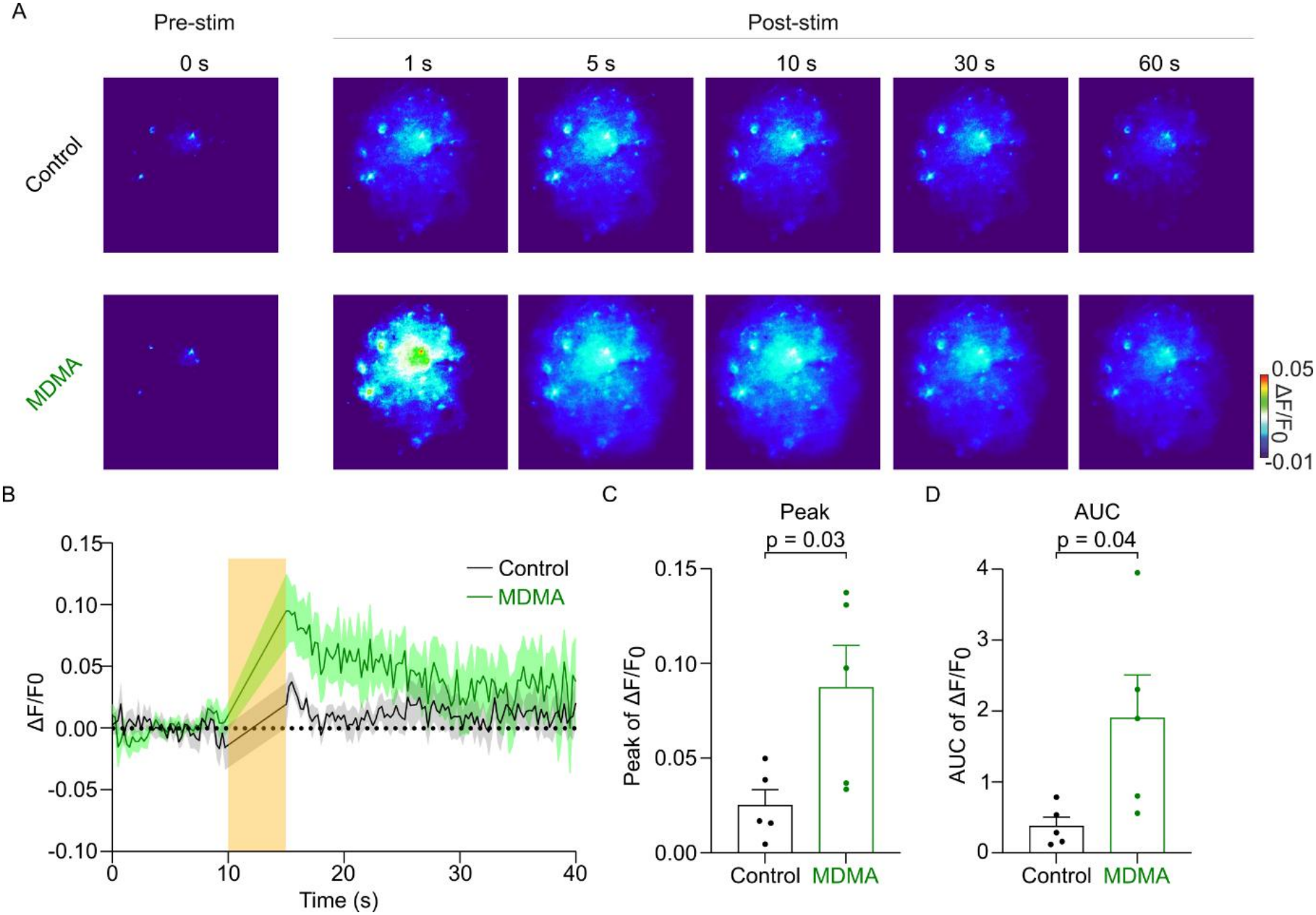
MDMA increased nigral dopamine release in the ITC_av_. **A.** Representative images of GRAB_DA2H_ ΔF/F_0_ in the ITC_av_ “Pre-stim” and at various timepoints following Chrimson-tdT stimulation, “Post-Stim” in Control or the presence of MDMA (10 µM). **B.** Group summary traces of the ΔF/F_0_ over time in response to optical stimulation in control, MDMA (10 µM). Shaded bar indicates time of optical stimulation of SN terminals. **C, D.** Bar charts summarising the Peak (C) and AUC (D) ΔF/F_0_ in control or MDMA 10 µM. Student’s two-tailed paired t-test. Each data point represents an individual experiment repeat, columns represent mean ± SEM.

## Discussion

This study found that dopamine acts at D1 receptors in the ITC_av_ to create a permissive state for synaptic plasticity that supports extinction learning. We found that rather than directly hyperpolarising ITC_av_ neurons, dopamine weakens GABAergic inhibition, thereby reducing inhibitory constraint and promoting activity-dependent strengthening of convergent glutamatergic inputs, likely including those from the BLA and prefrontal cortex. This is consistent with dopamine acting as it does in the lateral amygdala to gate LTP through reductions in feed forward inhibition^41^. Consistent with this mechanism, inhibition of our newly defined substantia nigra inputs to the ITC_av_ during shock omission prevented the extinction-associated synaptic facilitation required for fear extinction and markedly impaired both extinction learning and the subsequent recall. These findings indicate this nigral input acts not primarily to acutely alter behaviour through disinhibition of ITC outputs, but to enable plasticity that shapes future behavioural responses, in a way that is similar to the VTA inputs to the posterior BLA^17^.

When interpreting our findings we evaluated whether our *in vivo* manipulation selectively targeted nigral inputs to the ITC_av_. Although off-target effects cannot be excluded entirely, this appears unlikely because adjacent amygdala subdivisions are preferentially innervated by the VTA rather than the SN^7,42^, and our manipulation diminished synaptic plasticity within the ITC_av_. We further considered whether blockade of nigral glutamatergic transmission alone might account for the observed effects on extinction plasticity and learning. Although this is possible, we favour the explanation that it is nigral dopamine, possibly together with glutamate, as only approximately half of ITC_av_ neurons receive direct glutamatergic input, whereas elevating endogenous extracellular dopamine with cocaine disinhibited the entire ITC_av_ population and eOPN3 activation successfully prevented dopamine release, indicating that dopamine exerts a broad and powerful pro-plasticity influence.

Together with recent work on the ITC_dm_ and ITC_vm_, our findings support a broader model in which ventral ITC clusters, both ITC_vm_ and ITC_av_ as being activated by shock omission or fear extinction learning^3,9^ but that the fear extinction synaptic plasticity that is driven in these clusters^10,11^, may be influenced by different midbrain inputs. Whilst the mouse ITC_vm_ receives a mixed dopaminergic, GABAergic and some glutamatergic input predominately from the VTA^7^, our data indicates that that the rat ITC_av_ is innervated mainly by dopaminergic and glutamatergic input from the SN. This interpretation is consistent with prior anatomical evidence identifying SN^21–24^, but not VTA^17^, input to the ITC_av_ and that there is a significant VGlut2-dopamine population of SN neurons whose activity is modified by aversive stimuli^28^. To our knowledge this is the first evidence that nigral inputs to the amygdala, rather than inputs from the VTA, control aspects of fear learning. This difference is likely to have important functional consequences for when and how SN and VTA populations contribute to learning in distinct contexts or phases^20,43–47^. In addition, the SN-ITC_av_ pathway may preferentially promote excitation and plasticity because these inputs are glutamatergic, dopamine strongly disinhibits ITC_av_ neurons, and dopamine does not directly hyperpolarise them. By contrast, the VTA-ITC_vm_ input may be more inhibitory because of GABA co-transmission and D1 receptor activity mediates both disinhibition and directly inhibited these neurons^7^. In both the ITC_av_ and the ITC_vm_ dopamine activation of the Gs coupled D1 receptors triggers non-canonical inhibitory effects, perhaps due to high receptor density, and in the ITC_av_ the dopamine mediated quickening of IPSCs may result from shifting the release mechanism at ITC synapses. The impact of the VTA midbrain control of the ITC_vm_ has not been directly tested but direct inhibition^3^ or toxin deletion^12^ of the ITC_vm_ cluster does not alter extinction during learning but reduces extinction recall. This is distinct from our findings where both extinction learning and recall is reduced by inhibition of nigral inputs, which also occurs if D1 receptors are blocked in the neighbouring BLA^48^ or deleted^49^. This indicates that the ITC_av_ participates in within-session and between-session extinction whereas the nigral control of the ITC_vm_ participates in between-session extinction^3,12^ and suggests that extinction may drive an additional, potentially parallel, process in the ITC_av_.

In this, and earlier studies showing facilitation of the ITC inputs in fear extinction^10,11^, it remains unclear which glutamatergic synapses are facilitated but they could include both BLA–ITC_av_ and also synaptic inputs from the cortex, including the infra-limbic division^50^. The extinction-driven post-synaptic facilitation we observed would be expected to allow these inputs to more strongly activate the ITC_av_ neurons. The downstream consequences of extinction-related synaptic facilitation in the ITC_av_ and ITC_vm_^10^ are also likely to diverge because these clusters engage distinct output pathways. Both clusters influence the CeM^6,50^ and, through the direct inhibition of CeM-PAG projecting neurons that we have shown in this study, can regulate freezing, while also interacting with other ITC populations. However, the ITC_av_ also projects strongly to the ventral forebrain^8,30^, raising the possibility that extinction driven facilitation of BLA^18,29^ or cortex^51^ evoked ITC_av_ activity shapes a broader range of affective states beyond conditioned fear. This broader connectivity may help explain the involvement of ITCs in phenomena such as social buffering^52,53^ and in psychiatric conditions including depression or obsessive-compulsive disorder^54^.

The ITCs are enriched in genes associated with anxiety disorders, depression and neuroticism across species^55^, their disruption impairs extinction and affective responses in rodents^56^ and is associated with depressive disorder, anxiety and social deficits in humans^55,57^. The involvement of intercalated cells across multiple psychiatric domains^50,58^ suggests that ITCs are particularly strong candidates for reverse translation and may ultimately represent therapeutic targets for anxiety and depression related disorders^55^. Our finding indicate that SN-ITC_av_ inputs, likely mediated by dopamine, gate both fear extinction learning and recall has important implications for development of novel anxiety therapeutics and Parkinson’s disease therapies as nigral neurons degenerate much more severely than VTA neurons^59^. Given that impaired fear extinction is a feature of anxiety disorders^1^, nigral modulation of the ITCs may represent a promising substrate for anxiolytic therapies. More specifically, manipulating the strength of this synapse would be expected to manipulate the efficacy of fear extinction and deficient SN regulation of the ITC_av_ may contribute to extinction deficits generally and in dopamine related diseases such as Parkinson’s disease and attention deficit hyperactivity disorder^60^. Consistent with this, we found that MDMA, which enhances fear extinction learning across species^26^ and shows great promise when used in combination with prolonged exposure therapy to reduce PTSD symptoms^37,38^, significantly enhances both the magnitude and duration of the dopamine signal in the ITC_av_. This raises the possibility that dopaminergic recruitment of the ITC_av_ contributes to the extinction enhancing effects of MDMA when delivered into the amygdala or systemically^26,36,38^. The importance of the SN-ITC input identified in our study may also direct therapeutics for dopamine related disorders, such as Parkinson’s disease. These findings highlight the need for Parkinson’s disease stem cell-based therapies aimed at restoring dopaminergic function^23^ to consider strategies that restore the nigral–amygdala pathway. Disruption of this pathway has been associated with anxiety in Parkinson’s disease^61^, which is one of the key non-motor symptoms. Thus, targeting this circuit may offer an additional therapeutic benefit by addressing the common and distressing anxiety symptoms experienced by people with Parkinson’s disease^62^. Therapies focused on the nigral-amygdala pathway may be even more important in humans, given the relatively greater contribution of the SN to dopaminergic signalling in primates and humans^63^.

## Methods

### Materials and Methods

#### Subjects

All animal care and experimental procedures were approved by the Animal Care and Ethics Committee at the University of Sydney. Male Sprague Dawley rats were bred at Australian BioResources and delivered at 4 – 5 weeks of age. Upon arrival, rats were housed in groups in standard laboratory cages maintained at 22 ± 2 °C on a 12-hour light/dark cycle. All experimental procedures were conducted during the light phase. Animals had unrestricted access to water and standard laboratory chow.

#### Surgery

Rats were deeply anesthetized (5% isoflurane induction, 2-3% maintenance), heads were shaved and placed in stereotaxic apparatus (Model 942, Kopf Instruments) while maintaining incisor bar to achieve a flat skull position. Subcutaneous injection of carprofen (5mg/kg, Cenvet) and bupivacaine (5%, Cenvet) were made under the skin of the injection site. A single skin incision was made down the centre of the skull to expose the skull before burr holes drilled above the brain regions of interest. Viral injections were made by hydraulic pressure through a glass micropipettes. SN injections co-ordinates (relative to bregma) were (in mm) -5.4 AP ±2.15 ML -8.25 DV and the following viruses were injected 500 nL AAV5-hSyn-ChrimsonR-tdT; 500 nL AAV8-hSyn-hChR2(H134R)-GFP; 500 nL AAV5-hSyn-Chronos-GFP; 500nL AAV1-hsyn1-SIO-eOPN3-mScarlet or AAV1-hSyn-mScarlet was mixed 11 with AAV1.hSyn.Cre. For ITC_av_ injections, -2.0 AP ±4.1 ML -8.9 DV co-ordinates were used for 400 nL AAV9-hSyn-GRAB_DA2h_ injection.

For retrograde bead injections, 100 – 230 nl of rhodamine conjugated FluoSpheres^®^ Fluorescent Microspheres (Molecular Probes) was injected into the ventrolateral periaqueductal grey was using co-ordinates (relative to lambda, in mm) AP +1; ML: +/-0.65; DV: -6.2. Ex vivo electrophysiology was performed 4 – 14 days following injection.

For optical fibre experiments, four skull screws were inserted to secure the implant. Bilateral optical fibre cannula were then implanted targeting the ITC_av_, positioned 0.5 mm above the ITC_av_ site to minimize tissue damage and ensure effective light transmission. The coordinates for fibre implantation were AP −2.1 mm, ML ±4.2 mm, DV −7.75 mm.

#### Ex vivo slice imaging

Rats were deeply anaesthetised using isoflurane, decapitated and brains rapidly removed and placed into ice-cold cutting aCSF solution containing (in mM) 125 NaCl, 2.5 KCl, 1.25 NaH_2_PO_4_.2H_2_O, 2.5 MgCl_2_, 0.5 CaCl_2_, 25 NaHCO_3_ and 11 glucose. 280 µM thick coronal slices were acquired using a Leica V 1200s vibratome. Slices were maintained at 34°C in cutting aCSF that was keep at pH 7.4 by 95% O2 and 5% CO2 for at least 1 hour.

After recovery, slices were placed in an imaging chamber and perfused with recording aCSF (in mM) 125 NaCl, 2.5 KCl, 1.25 NaH_2_PO_4_.2H_2_O, 1 MgCl_2_, 2 CaCl_2_, 25 NaHCO_3_ and 11 glucose at a flow rate of 2mL/min. An upright Olympus BX51WI was equipped with an ANDOR iXon life 888 EMCCD camera (Oxford instruments, UK) controlled using Micro-Manager 2.0 (NIH). Slices were imaged using a x10/0.3-numerical-aperture (NA) water-immersion objective, or a x40/0.8 NA water-immersion objective. Fluorophores were excited using a CoolLED illumination system. Specifically, green fluorescence was excited by the 400-500 nM LED wavelength which was filtered through an excitation filter with a centre wavelength of 485 (475-495 nM, Semrock, USA). Red fluorescence was excited by the 500-750 nM LED wavelength which was filtered through an excitation filter with a centre wavelength of 586 nM (510-538 nM, Semrock, USA). Green fluorescence was collected using a 510-540 nM filter and red fluorescence was collected using a 611-645 nM filter (Semrock, USA). The dual-band excitation filters allowed for simultaneous excitation and emission for both green and red fluorescence (Brightline Pinkel filter set, Semrock, USA) Full frame (512×512 pixels) was captured at a rate of 4 Hz. For optical stimulations, the 40x objective was placed above the ITC_av_. Imaging and stimulation were synchronised using an Arduino board with custom-written software. During imaging, drugs were applied via bath application at a flow rate of 2 mL/min. Images were analysed using FIJI (NIH)^64^. The change in fluorescence was measured by circling regions of interest (ROIs) of an image in FIJI. The ROIs measured mean gray value over each captured frame. Measurements were then imported into Excel and the ΔF/F_0_ was calculated using as (F_i_-F_baseline_)/F_baseline_, where F_i_ is the ROIs mean fluorescence for each frame and F_baseline_ is the average fluorescence for 20 frames before stimulation or 2 minutes prior to drug application.

Area under the curve (AUC) measurement were calculated using GraphPad Prism’s integrated analysis function. In brief, fluorescent images were corrected or photobleaching using ImageJ’s bleach correction plugin. AUC values were computed using the trapezoidal rule from stimulus onset until the end the recordings. The custom-written code for ImageJ macro and Arduino control has been provided by Professor Yulong Li (Peking University) and is available at https://github.com/OTsensor/elec_stim_arduino^65^.

#### Electrophysiology

Slices were acquired and perfused with recording aCSF as above. Temperature was maintained between 34°C using an inline heater (Warner instrument). Slices were visualised using an OIympus BX51 microscope with a 40x water immersion objective and Dodt gradient differential interference contrast optics. Patch pipettes were made using a P-1000 micropipette puller (Sutter Instruments) with a resistance of 3-5 MOhms. Pipettes were filled with a caesium based internal solution containing (in mM) 140 CsCl, 5 HEPES, 10 EGTA, 2 CaCl_2_, 2 Mg_2_ATP, 0.3 NaGTP and 3 QX-314.Cl (pH 7.3, osmolarity 280 - 285 mOsm) or potassium based internal solution containing (in mM) 135 K-gluconate, 8 NaCl, 2 Mg_2_ATP, 0.3 NaGTP, 11 EGTA, 10 HEPES with pH 7.3 and 280 – 285 mOsm/L. For retrograde bead electrophysiology experiments (Fig. 4). in which CeM neurons were recorded, the internal solution was 140 CsCl; 10 HEPES; 0.5 EGTA; 1 MgCl2; 6 QX-314; 2 Mg-ATP; 0.3 Na-GTP (pH 7.3; 280 - 285 mOsm) with 0.1% biocytin for follow up visualisation of neurons.

ITC_av_ neurons were identified by their shape, size, density of neuron and ventral-medial location relative to the BLA. ITC_av_ neurons were voltage or current clamped using a patch-clamp amplifier (Multi-clamp 700B, Axon Instruments, Forster city, CA, USA). Current signals were filtered at 5 kHz and sampled at 20 kHz. Series resistance (≤ 20 MΩ) was compensated by 60% and monitored for the duration of the experiment. Recordings were not kept if series resistance changed by 20% or more. For recordings using K-gluconate internal solutions recordings and measurement have not been adjusted for the liquid junction potential of -13.6 mV. Synaptic currents were evoked by placing tungsten bipolar stimulating electrodes (115 μm spacing) within the nucleus of the presynaptic neuron. Paired-pulse stimulation was performed at 20 Hz (inter-stimulus interval of 50 ms). GABAergic IPSCs were recorded in the presence of CNQX to block AMPA/kainate receptors. As ITC_av_ neurons were clamped at -70 mV, NMDA receptors were blocked by Mg^2+^. Glutamatergic synaptics were recorded in the presence of the GABA_A_ antagonists picrotoxin and SR95531.

For the K-gluconate internal solution and ACSF the calculated reversal potentials were E_K_ −105.6 mV, E_Na_ +76.8 mV and E_Cl_ −74.5 mV. During the oPSC experiments (Fig. 1), holding at -70 mV inward PSCs are predominately carried by cations and holding at 0 mV outward PSC are predominantly carried by Cl^-^. Synaptic jitter was calculated as the standard deviation of the latency to onset (time from stimulation to 1% of peak amplitude of eIPSC). Connections were considered monosynaptic if jitter of the latency of onset was < 0.7 and polysynaptic if jitter ≥ 0.7.

The paired-pulse ratio (PPR) was determined as the mean (2nd PSC amplitude/1st PSC amplitude). The following synaptic kinetic characteristics were measured: rise time- assessed as the time taken from 20 to 80% of the peak; decay- was fitted to a double exponential consisting of a fast component and a slow component, weighted time decay was determined as

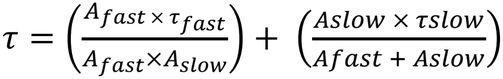

The concentration response curve (Fig. 2H) was fitted using a four parameter non-linear regression, with the bottom constrained to 0.

#### Behavioural paradigms

The rats were handled daily by the experimenters for the 3 days before the start of fear conditioning to reduce stress associated with the behavioural procedures. Rats were habituated to the Med Associates chamber for 10 minutes while connected to the attached patch cord for 1 day before the start of fear conditioning.

Fear conditioning was conducted in context A. Contexts A and B were distinguished by visual and olfactory cues, consisting of Perspex inserts with vertical or horizontal stripes and distinct odours provided by diluted peppermint and rosewater solutions. A four-minute baseline period was followed by 4 presentations of a conditioned stimulus (CS) and an unconditioned stimulus (US) with an inter-trial interval (ITI) of 180 seconds. The CS was a 30-second tone (7.5 kHz, 80 dB), which co-terminated with a 1 second scrambled foot shock (0.7 mA).

Fear extinction took place in context B, 24 hours after conditioning. Prior to start of the experiment animals were attached to the patch cord. A two-minute baseline period was followed by 10 CS presentations with an ITI of 9 minutes. All animals received 5 seconds of light delivery (512 nm) during each of the 10 extinction-learning trials. Animals in the Paired-eOPN3 and control groups received photoinhibition that was co-terminated with the CS to cover the US anticipation period and continued for an additional 3 seconds, whereas animals in the Unpaired-eOPN3 group received photoinhibition unpaired with the US anticipation, beginning 1 min after CS termination.

Extinction retrieval was tested in context B, 24 hours after the extinction session. This session included a 2-minute baseline followed by 4 CS presentations with an ITI of 2 minutes.

All behavioural sessions were video recorded, and freezing behaviour during 30 seconds of the conditioned stimulus presentations was scored manually. Freezing was defined as the absence of all movement except respiration for a minimum duration of 2 seconds. To minimise potential observer bias and ensure objective assessment of freezing behaviour, researchers scoring freezing were blinded to the experimental group allocation of each animal.

Exclusion criteria: two of the 30 animals were excluded from the study due to failure to acquire fear conditioning. Additionally, data from six animals were excluded if AAV expression in the substantia nigra could not be confirmed, if there was evidence of viral spread to neighbouring regions, or if cannula placement in the ITC_av_ could not be verified.

Freezing behaviour was quantified as a percentage of total time and used as the primary measure of conditioned fear. For extinction learning, data were combined into 5 blocks. Behavioural data from fear conditioning, extinction learning, and extinction retrieval sessions were analysed using two-way ANOVA. When a significant interaction or main effect was detected, Tukey’s multiple comparisons test was used for post hoc analysis to determine specific group differences.

#### Immunohistochemistry

At the conclusion of ex vivo imaging and electrophysiology experiments, tissue was post-fixed in 4% paraformaldehyde (PFA). Following behaviour, animals were transcardially perfused with PBS and PFA before brain extraction and sectioned at 40 µm using a cryostat microtome at −18 °C. Fixed brain slices were washed in PBS and blocked in 10% normal donkey serum, 0.5% BSA, and 0.3% Triton X-100 for 1 h at room temperature. Slices were incubated for 48 h at 4 °C with primary antibodies: sheep anti-TH (Abcam, Ab1542 1:1000) and rabbit anti-RFP (Rockland, 600-401-3791:1000) in 5% donkey serum, 0.1% BSA, and 0.3% Triton X-100. After washing, slices were incubated with secondary antibodies, donkey anti-sheep Alexa Fluor™ 488 (1:500), donkey anti-rabbit Alexa Fluor™ 565 (1:1000) or Streptavidin (Alexa Fluor™ 647 Conjugate (Invitrogen™, S32357) for 2 h at room temperature. DAPI (2 µg/mL) was added during the last 30 min of secondary incubation. Slices were washed, mounted with Fluoromount-G, coverslipped, and stored at 4 °C until imaging. Viral expression and cannula placement were visualized with a Leica Thunder 3D microscope. For TH and mScarlet immunofluorescence in the SN and ITC_av_, images were acquired using a Nikon C2 confocal microscope.

#### Drugs

All drugs were made into stock solutions and diluted into the final working concentration in recording aCSF immediately before superfusion. CNQX, SR95531 and SCH 23390 were purchased from Abcam (Cambridge, UK). Dopamine was from Cayman Chemicals (Michigan, USA). Picrotoxin, met-enkephalin, kynurenic acid were from Sigma Aldrich (Missouri, USA). Cocaine and MDMA was purchased from the National Measurement Institute (Australia).

#### Statistics

Statistical analysis was performed on GraphPad Prism (GraphPad, San Diego, CA, USA). All results are expressed as mean ± SEM unless stated. Statistical tests are as stated in text and were considered to be significant if p < 0.05.

## Data availability

Data is available from the corresponding author upon reasonable request

## Acknowledgements

Acknowledgments to Prof. Yulong Li for the code used for imaging acquisition and analysis

## Author contributions

E.E.B. supervised the study. E.E.B., S.D.P., G.P.M., and B.L.W. contributed to the experimental design. S.D.P., E.E.B., G.C.G., B.L.W. and S.A.K. performed electrophysiology. S.D.P, R.W., N.R. and J.F. performed imaging. N.R. performed behaviour. S.D.P., R.W., N.R, B.L.W., J.F. and M.K. performed stereotaxic surgeries. S.D.P., R.W., S.R.G. and N.R. performed immunohistochemistry. S.D.P., R.W. and N.R. performed statistical analysis. S.D.P. made the figures. E.E.B. and S.D.P. wrote the manuscript.

## Abbreviations

aCSF: artificial cerebrospinal fluid
AAV: adeno-associated virus
AMPA: α-amino-3-hydroxy-5-methyl-4-isoxazolepropionic acid
ANOVA: analysis of variance
AP: anteroposterior
AUC: area under the curve
BLA: basolateral amygdala
BSA: bovine serum albumin
CeA: central nucleus of the amygdala
CeM: medial division of the central nucleus of the amygdala
ChR2: channelrhodopsin-2
CNQX: 6-cyano-7-nitroquinoxaline-2,3-dione
CS: conditioned stimulus
DA: dopamine
DAPI: 4′,6-diamidino-2-phenylindole
DAT: dopamine transporter
DV: dorsoventral
eEPSC: evoked excitatory postsynaptic current
eIPSC: evoked inhibitory postsynaptic current
EMCCD: electron-multiplying charge-coupled device
eOPN3: engineered (mosquito-derived) opsin 3, an inhibitory light-activated GPCR
E-Ext: early extinction
ER: extinction recall
ET: extinction training
FC: fear conditioning
GABA: γ-aminobutyric acid
GFP: green fluorescent protein
GIRK: G protein-coupled inwardly rectifying potassium channel
GPCR: G protein-coupled receptor
GRABDA2h: G protein-coupled receptor activation-based dopamine sensor 2h
Im: main island (of the intercalated cells)
ITC: intercalated cell cluster
ITC_av_: anteroventral intercalated cell cluster
ITC_dm_: dorsomedial intercalated cell cluster
ITC_vm_: ventromedial intercalated cell cluster
ITI: inter-trial interval
KYNA: kynurenic acid
L-Ext: late extinction
LED: light-emitting diode
LTP: long-term potentiation
MDMA: 3,4-methylenedioxymethamphetamine
ME: met-enkephalin (methionine-enkephalin)
ML: mediolateral
MOR: µ-opioid receptor
mPFC: medial prefrontal cortex
NA: numerical aperture
NMDA: N-methyl-D-aspartate
oPSC: optically evoked postsynaptic current
PAG: periaqueductal grey
PBS: phosphate-buffered saline
PFA: paraformaldehyde
PPR: paired-pulse ratio
PTSD: posttraumatic stress disorder
RFP: red fluorescent protein
RM: repeated measures
ROI: region of interest
SEM: standard error of the mean
tdT: tdTomato
TH: tyrosine hydroxylase
US: unconditioned stimulus
VGluT2: vesicular glutamate transporter 2
vlPAG: ventrolateral periaqueductal grey
VTA: ventral tegmental area

## Supplementary Figures

**Supplementary Figure 1.**
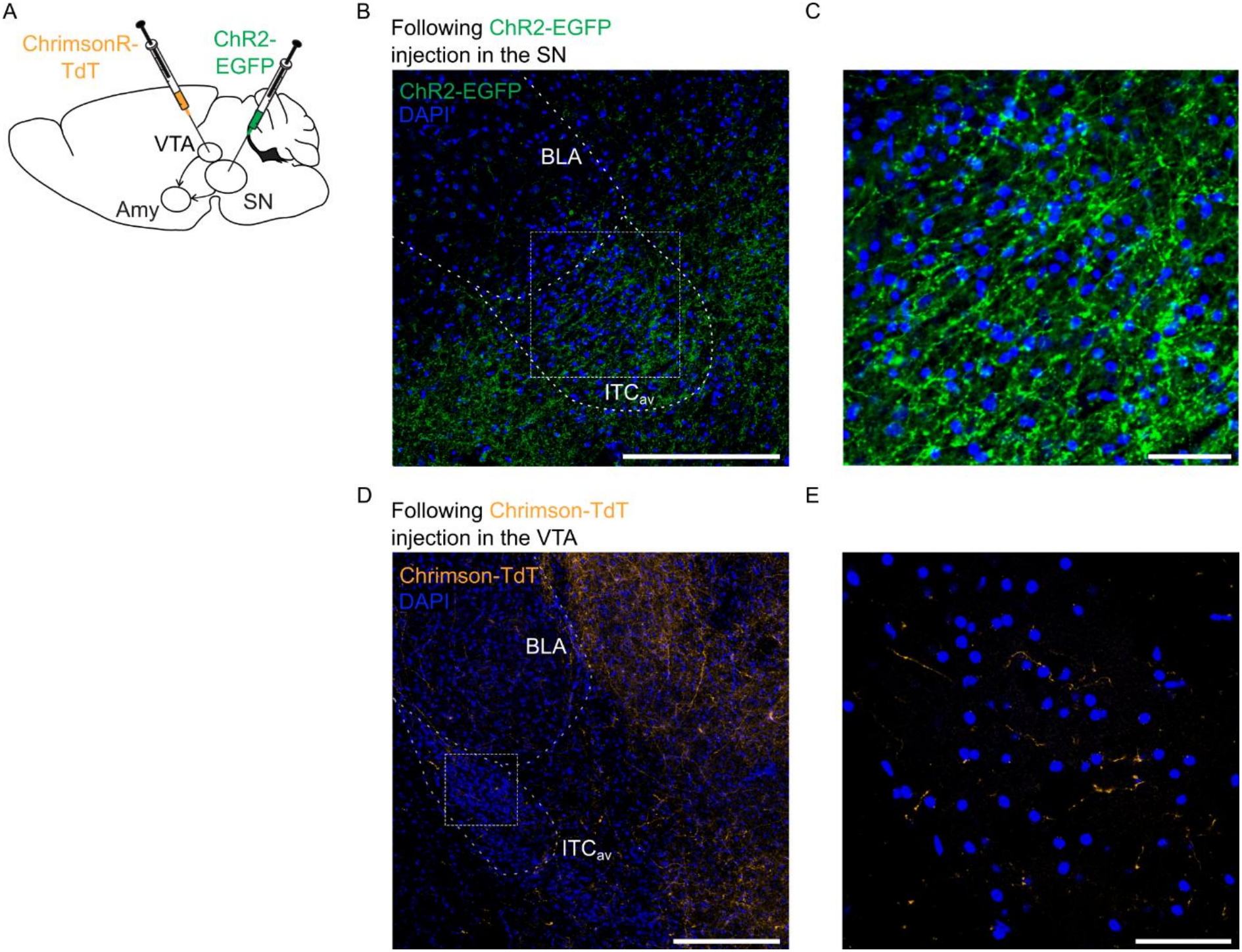
The substantia nigra makes dense projections to the ITC_av_. **A.** Schematic of nigral AAV8-hSyn-ChR2(H134R)-EGFP or VTA AAV5-hSyn-ChrimsonR-tdT injection. **B, C.** Images showing dense EGFP fluorescence in the ITC_av_ after AAV8-hSyn-ChR2(H134R)-EGFP injection in the SN (B; scale bar 250 µm); (C) Higher magnification image of area shown in white box in (scale bar 50 µm). **D, E.** Images showing sparse TdT fluorescence in the ITC_av_ after AAV5-hSyn-ChrimsonR-tdT into the VTA (D; scale bar 250 µm); (E) Higher magnification image of area shown in white box in D (scale bar 50 µm).

**Supplementary Figure 2.**
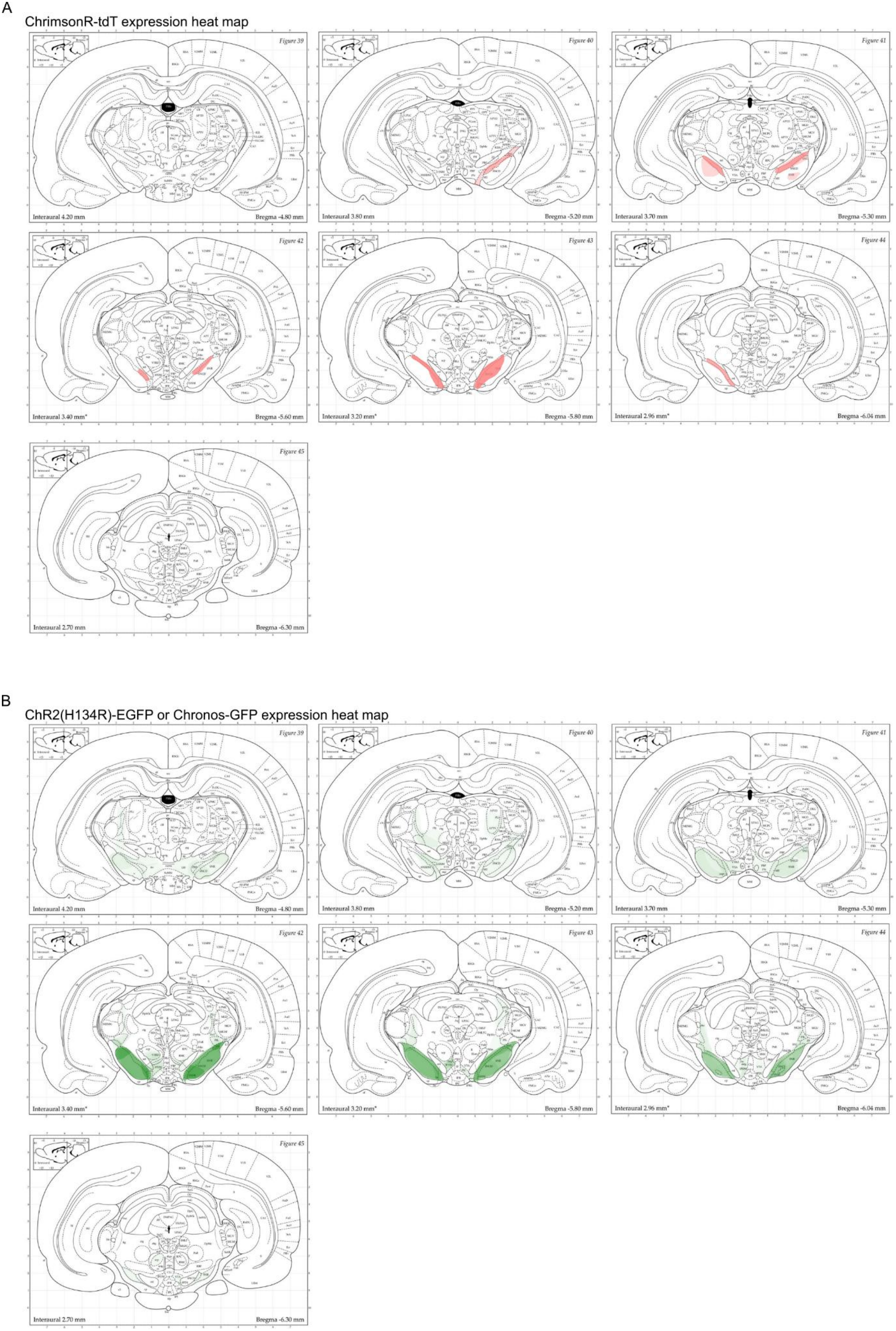
Substantia nigra expression distribution of excitatory opsins to investigate neurotransmitter release. **A.** Summary of ChrimsonR-tdT injection sites locations across animals at different bregma coordinates following injection of AAV5-hSyn-ChrimsonR-tdT for slice imaging. Maps were generated by reconstructing labelled cell body locations across animals onto common anatomical sections. Darker colours indicate regions containing greater numbers of labelled cell bodies, n = 3 animals. **B.** Summary of CHR2-GFP or Chronos-GFP injection sites locations across animals at different bregma coordinates following injection of AAV8-hSyn-hChR2(H134R)-GFP or AAV5-hSyn-Chronos-GFP for slice electrophysiology. Maps were generated by reconstructing labelled cell body locations across animals onto common anatomical sections. Darker colours indicate regions containing greater numbers of labelled cell bodies, n = 21 animals.

**Supplementary Figure 3.**
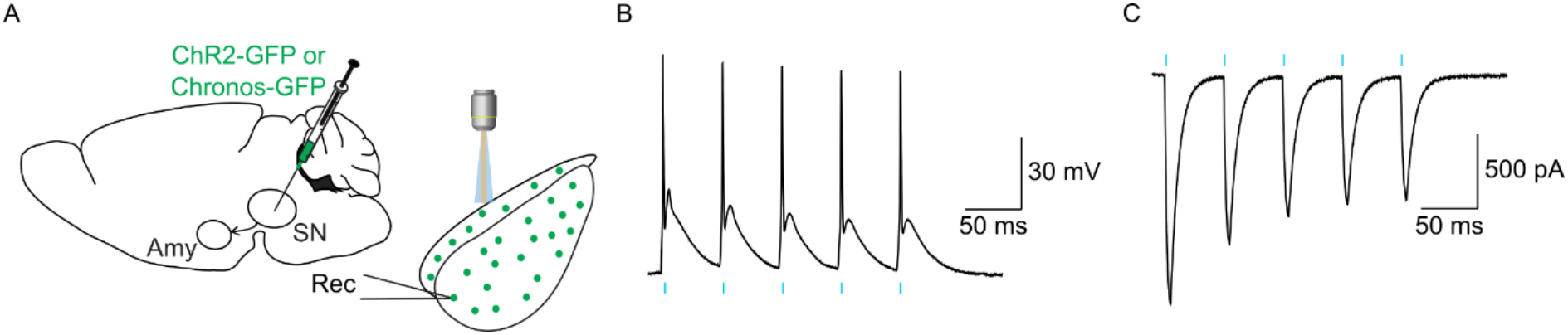
Optical stimulation of excitatory opsins activated SN neurons. **A.** Left, schematic of nigral AAV8-hSyn-ChR2(H134R)-GFP or AAV5-hSyn-Chronos-GFP injection. Right, diagram of the substantia nigra demonstrating the slice electrophysiology setup. **B,** Representative traces of recordings from GFP+ SN neurons in current clamp showing that blue light pulses induced action potentials (n = 14 neurons from 8 animals). **C.** Representative traces of recordings from GFP+ SN neurons in voltage clamp showing that blue light induces inward currents. (n = 5 neurons from 3 animals)

**Supplementary Figure 4.**
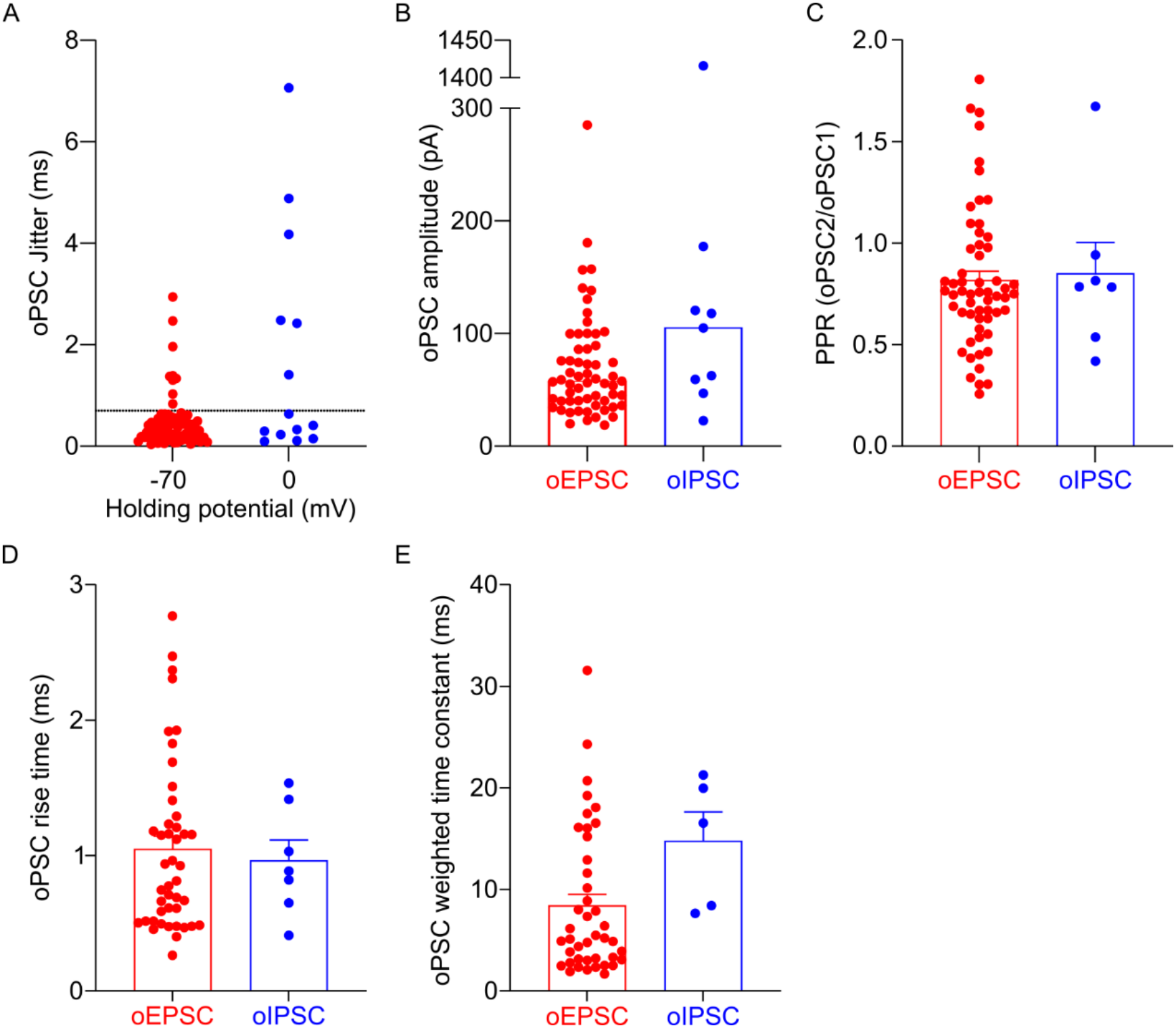
Optogenetic post-synaptic currents properties. **A.** Scatter plot showing the synaptic jitter of the oPSCs latency to onset measured at holding potentials of 0 mV or -70 mV. Synaptic responses with a jitter value of < 0.7 were classified as monosynaptic. **B – E.** Scatter plots showing synaptic physiology properties of oPSCs classified as monosynaptic and either glutamatergic (red) or GABAergic (blue). Properties plotted are B: oPSC amplitude, C: PPR of oPSCs in response to paired optical stimuli 50ms apart, D: oPSC rise time and E: the decay weighted time constant of oPSCs **(B – E)** Formal statistical comparisons of differences between glutamatergic and GABAergic oPSC properties not performed due to under-powered GABAergic group. Each data point represents an individual experiment, columns and averages represent mean ± SEM.

**Supplementary Figure 5.**
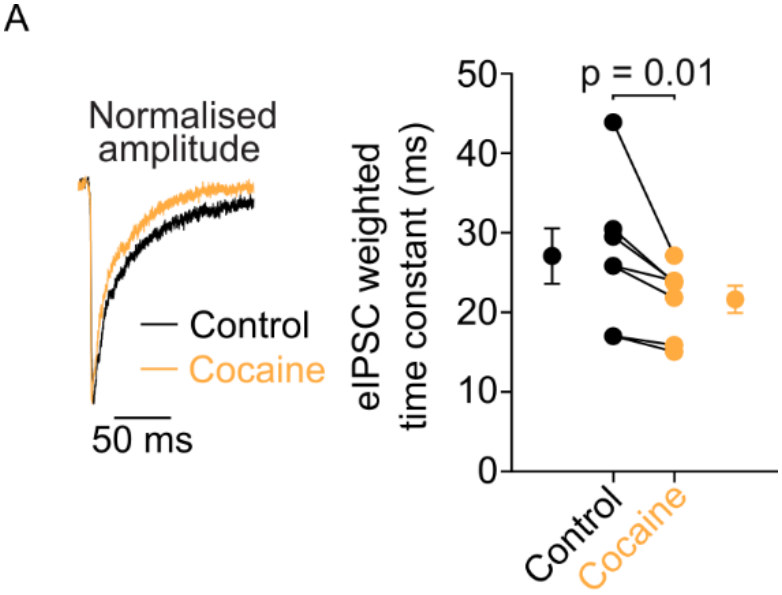
Cocaine quickens eIPSC decay kinetics in the ITC_av_. **A.** Left: eIPSCs recorded from ITC_av_ normalised to their peak amplitude under control conditions and in cocaine (10 µM). Right, summary plot of eIPSC weighted time constant before and during cocaine (10 µM). Indicating cocaine significantly quickened the weighted time constant of local ITC_av_ eIPSCs. Student’s two-tailed paired t-test, data points connected by a line represent data from an individual neuron, grouped data shown as mean ± SEM.

**Supplementary Figure 6.**
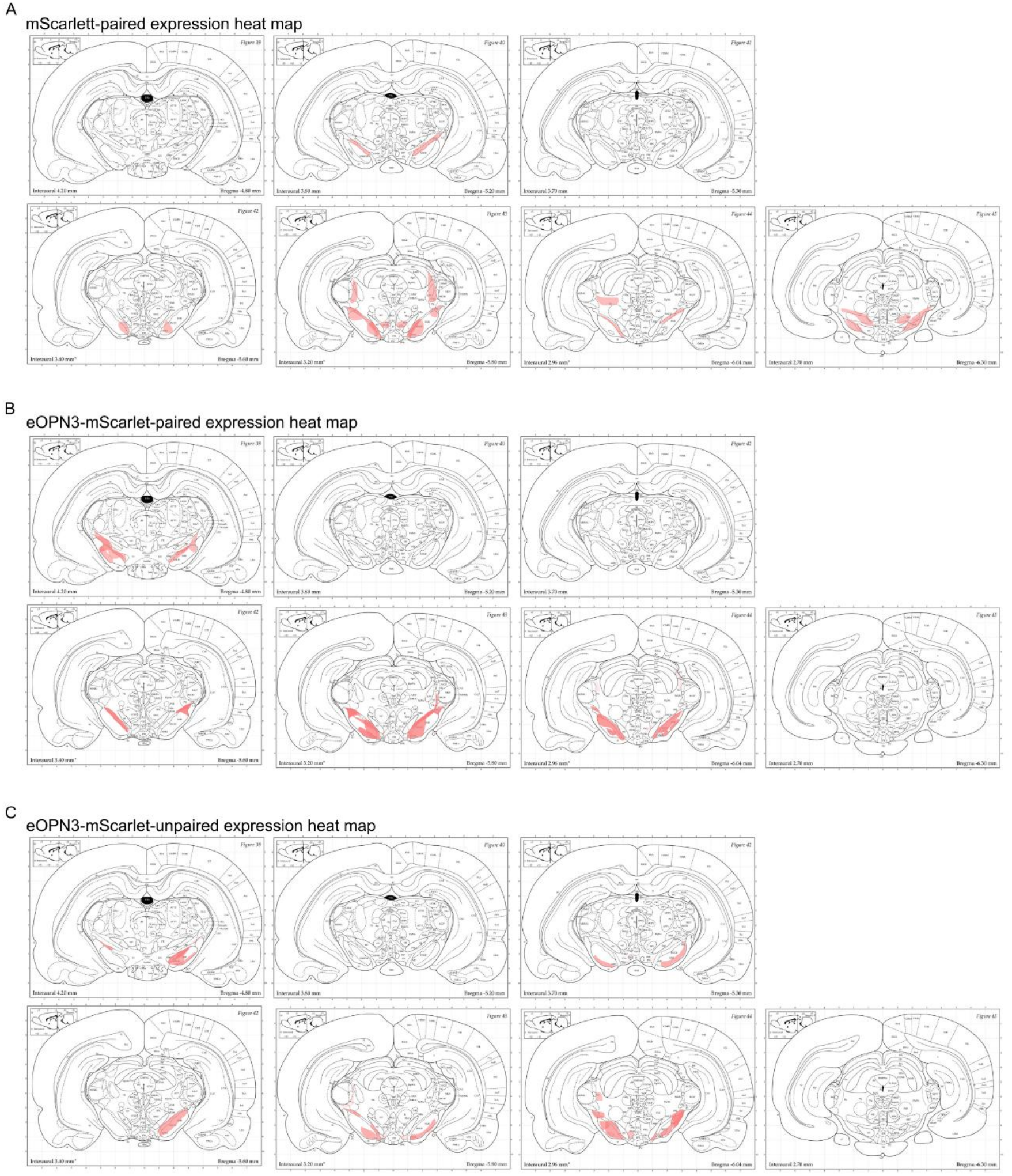
SN expression distribution for fear extinction behavioural paradigm. **A.** Summary of mScarlett injection sites locations across animals at different bregma coordinates following injection of AAV1-hSyn-mScarlet in mScarlett-paired group rats. N = 7. **B.** Summary of mScarlett injection sites locations across animals at different bregma coordinates following injection of AAV1-hSyn-eOPN3-mScarlet in eOPN3-paired group rats. N = 8. **C.** Summary of mScarlett injection sites locations across animals at different bregma coordinates following injection of AAV1-hSyn-eOPN3-mScarlet in eOPN3-unpaired group rats. N = 7. Maps were generated by reconstructing labelled cell body locations across animals onto common anatomical sections. Darker colours indicate regions containing greater numbers of labelled cell bodies

